# GluN3A suppresses synaptic NMDA-receptor responses by displacing synaptic GluN2 in stem cell-derived human neurons

**DOI:** 10.64898/2026.12.28.777206

**Authors:** Jinzhao Wang, Rui Lu, Xiao Han, Jordan Ray Robbins, Marius Wernig, Thomas C. Südhof

## Abstract

NGN2-induced human neurons (iN cells) derived from pluripotent stem cells generally exhibit weak or undetectable synaptic NMDA-receptor responses, significantly limiting their utility for neuropsychiatric disease research. Here, we show that iN cells abundantly express non-canonical NMDA-receptor GluN3A subunits in addition to canonical GluN1 and GluN2 subunits. Deletion of GluN3A enables robust synaptic NMDA-receptor responses that are re-suppressed by re-expression of GluN3A, which is frequently localized near synapses. STED super-resolution microscopy revealed that in control neurons, GluN2B is largely extrasynaptic but is shifted to synapses by the GluN3A deletion. Single-cell transcriptomics identified high co-expression of GluN3 subunits with GluN1 in select neuron types in mouse and human brain, suggesting that displacement of synaptic GluN2-containing NMDA-receptors by GluN3-containing receptors is a general physiological process. In GluN3A-deficient iN cells, moreover, the autism-associated *NLGN1* deletion produced a profound NMDA-receptor impairment, demonstrating the translational utility of our approach. Thus, GluN3A-containing receptors displace synaptic GluN2-containing NMDA-receptors in human iN cells, suggesting a general mechanism for regulating NMDA-receptor responses in neurons via GluN3A expression.

**Significance Statement:** The lack of robust synaptic NMDA-receptor responses in human neurons derived from pluripotent stem cells limits their utility for neuropsychiatric disease research. Here, we report an approach to recover synaptic NMDA-receptor responses in NGN2-induced human neurons and demonstrate its use to analyze an autism-linked mutation in *NLGN1*. Specifically, we show that human induced neurons express high levels of the glutamate-insensitive NMDA-receptor subunit GluN3A that displaces active GluN2 subunits from synapses, thereby repressing NMDA-receptors. Deletion of GluN3A uncovers robust synaptic NMDA-receptor responses in induced human neurons that are re-suppressed by re-expression of GluN3A. Deletion of GluN3A enabled analysis of *NLGN1* mutations that we show impair both AMPA- and NMDA-receptor responses, confirming the utility of our approach for analyses of neuropsychiatric disorders.

## INTRODUCTION

Human pluripotent stem cell-derived neurons are widely used to study human synapse development and disease-associated synaptic phenotypes (1–7). However, synaptic NMDA-receptor (NMDAR) currents are generally weak or undetectable in commonly used stem cell-derived human neurons (1, 8–11). In particular, *NGN2*-induced human neurons (iN cells) are commonly employed in translational neuroscience because of their robust synapse formation and reliable AMPAR-mediated synaptic responses (1, 10, 12–19) but exhibit only minute NMDAR-mediated synaptic responses. This limitation hinders the utility of *NGN2*-iN cells for translational studies of neuropsychiatric disorders involving NMDARs (13, 20, 21), although these cells have proved useful for studying presynaptic dysfunction (22) and NMDAR-dependent firing in the absence of extracellular magnesium (23).

Despite the absence of robust evoked NMDAR-mediated excitatory postsynaptic currents (EPSCs), *NGN2*-iN cells exhibit large whole-cell currents in response to focal application of NMDA with a picospritzer, suggesting that functional NMDARs are present on the cell surface outside synapses (17). Although EPSCs were reported in iN cells at positive membrane potentials used to measure apparent NMDAR currents, at day 28 these EPSCs were largely blocked by the AMPAR antagonist NBQX, indicating that they constituted AMPAR- instead of NMDAR-mediated currents (17). Prolonged culture (DIV58–65) of iN cells eventually yields resolvable synaptic NMDAR responses, but these responses remain small in contrast to AMPAR responses and to the robust currents induced by exogenously applied NMDA (24). The molecular mechanisms that keep functional NMDARs out of synapses in iN cells remain unclear. Combining NGN2 induction with developmental patterning has yielded human neurons with some NMDAR-mediated synaptic transmission (17), and small-molecule treatment has accelerated the maturation of human stem cell-derived neurons (25).

Previous studies demonstrated that GluN3A negatively regulates NMDAR-mediated currents and excitatory synapse maturation, suggesting a role for GluN3A in controlling synapse development (26–29). Here, we demonstrate that human iN cells express high levels of GluN3A, which forms heterotetramers with GluN1 similar to GluN2 subunits (30–32). Different from GluN2-containing receptors, however, GluN3-containing receptors do not mediate glutamate-stimulated NMDAR EPSCs (33–37). Strikingly, we find that deletion of GluN3A from iN cells uncovers robust synaptic NMDAR responses, whereas control iN cells exhibited virtually no synaptic NMDAR currents. The unmasking of synaptic NMDARs by the GluN3A deletion was highly specific and did not alter AMPAR-mediated EPSCs or the global glutamate receptor responsiveness. Importantly, we observed that GluN3A localizes near synapses. Furthermore, we document that GluN3A re-expression causes a re-suppression of synaptic NMDARs in GluN3A-deficient neurons, suggesting that GluN3A-containing receptors displace GluN2-containing receptors from synapses. Analyses of human and mouse transcriptomes indicate that multiple types of neurons co-express GluN3A with GluN1 and GluN2, suggesting that the mechanism of NMDAR suppression we describe here is physiologically relevant. Finally, we show that our approach to unmasking NMDARs in human neurons enables translational studies by demonstrating that an autism-associated *NLGN1* deletion causes a major suppression of NMDAR-responses in human iN cells when these are examined on a GluN3A knockout background. Therefore, our data establish not only a mechanism of NMDAR regulation via GluN3A expression in iN cells but also a new approach to employing human iN cells for translational studies of neuropsychiatric disorders that frequently involve changes in NMDAR-mediated synaptic responses.

## RESULTS

### Functional extrasynaptic NMDARs in human neurons derived from stem cells

To confirm previous conclusions that NGN2-induced human neurons derived from stem cells exhibit weak or undetectable NMDAR EPSCs despite robust AMPAR EPSCs (1, 11, 12, 38), we measured action potential-evoked AMPAR- and NMDAR-EPSCs in wild-type (WT) iN cells on differentiation days 35–42 (Fig. 1 A and B). iN cells displayed large, consistent AMPAR-EPSCs in all cells tested (18/18 cells in 6 independent cultures), with a mean amplitude of 1.50 ± 0.23 nA and a decay time constant of 2.03 ± 0.27 ms (Fig. 1 C and D). NMDAR-EPSCs, however, were detected in only 2 of 18 cells, with tiny amplitudes of 15.9 and 7.9 pA (Fig. 1E).

**Fig. 1.**
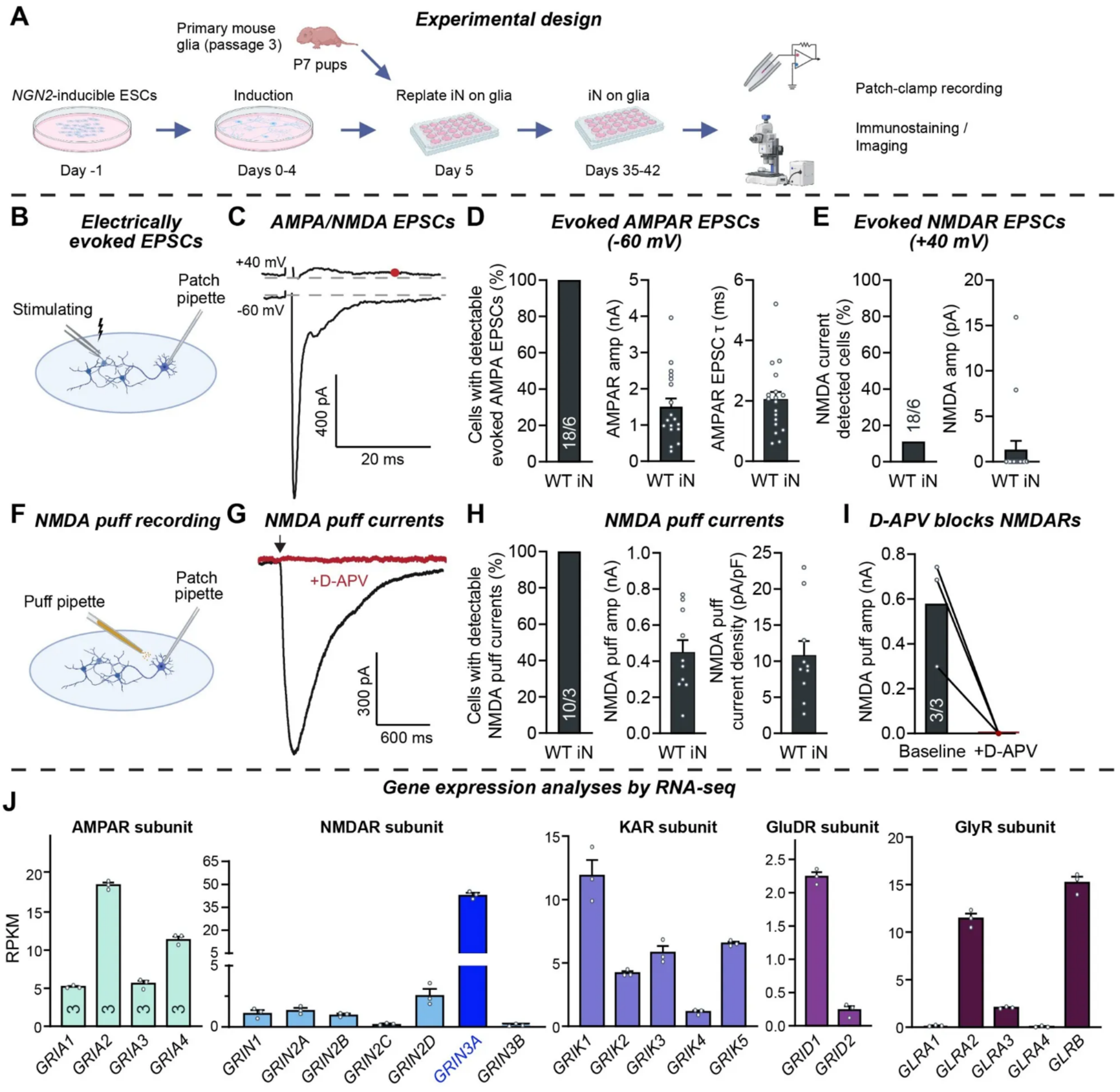
NMDARs are predominantly extrasynaptic in NGN2-induced human neurons (iN cells) **(A)** Experimental design. On day 0, doxycycline was added to human embryonic stem cells to induce expression of *NGN2*. On day 5, differentiating neurons were replated on primary mouse glia to support synaptogenesis (1). WT denotes iN cells derived from wild-type H1 cells that were not transduced with a CRISPR vector. (B) Schematic of EPSC recordings evoked by extracellular stimulation. **(C)** Representative evoked AMPAR and NMDAR EPSCs recorded on differentiation days 35–42 at −60 mV and +40 mV, respectively (the red dot indicates the time point used for quantifying NMDAR amplitudes). (D) Summary graphs of the success rate of AMPAR EPSC detection (left), amplitude (middle), and decay time constant (right). AMPAR EPSCs were detected in 18/18 cells from 6 independent differentiations. (E) Summary graphs of the success rate of NMDAR EPSC detection (left) and amplitude (right). NMDAR EPSCs were detected in 2/18 cells from 6 independent differentiations. We assigned an amplitude of zero to cells without detectable NMDAR EPSCs when calculating the mean. **(F)** Schematic of whole-cell recordings during focal NMDA application. **(G)** Representative whole-cell currents evoked by NMDA puffs (100 µM) in the absence and presence of D-APV (100 µM). Recordings in (F–I) were obtained on differentiation days 35–42. **(H)** Summary graphs of the fraction of cells with detectable NMDA puff-evoked currents (left), amplitude (middle), and current density (right). NMDA puff-evoked currents were detected in 10/10 cells from 3 independent differentiations. **(I)** Paired NMDA puff-evoked current amplitudes before and during D-APV application. **(J)** RNA-seq analysis of ionotropic glutamate- and glycine-receptor subunit expression in human iN cells identifies high GluN3A expression levels. Data are from bulk RNA-seq of human iN cells from three independent differentiations. Bars show means ± SEMs except for detection-frequency graphs and the paired data in (I); points represent individual cells or independent differentiations in (J). Lines in (I) connect measurements from the same cell (numbers in graphs denote number of analyzed cells/independent cultures (D, E, H, I) or of independent differentiations (J)).

Although confirming previous studies, these results do not reveal whether NMDARs are present. We therefore asked whether the rarity of evoked NMDAR-EPSCs reflects a general lack of functional NMDARs by measuring the response of iN cells to exogenously applied NMDA. Remarkably, focal NMDA application (“puffing”) evoked robust inward currents in all cells examined (10/10 cells in 3 independent cultures), with a mean amplitude of 0.445 ± 0.072 nA and a mean current density of 10.71 ± 2.08 pA/pF (Fig. 1 F–H). D-APV abolished these NMDA-evoked currents in all three cells tested (Fig. 1I). Passive membrane properties of all neurons analyzed were unremarkable (*SI Appendix*, Fig. S1A). Thus, functional NMDARs are present in iN cells but contribute little to evoked synaptic responses, suggesting that NMDARs are largely extrasynaptic in iN cells.

### iN cells express high levels of GluN3A

We next examined the transcriptional profile of glutamate receptors in iN cells in order to assess which types of receptors are expressed. We analyzed bulk RNA-seq data from our human iN cell cultures (Fig. 1J) and separately examined a published NGN2-iN cell transcriptomic dataset (*SI Appendix*, Fig. S2A) (39) and determined the expression levels of ionotropic glutamate- and glycine-receptor subunits.

We found that iN cells express all four AMPAR isoforms, with GluA2 and GluA4 being most abundant (Fig. 1J). As regards NMDARs, iN cells express the obligatory NMDAR subunit GluN1 and the canonical GluN2A, GluN2B and GluN2D subunits at similar, modest levels, but produce surprisingly high levels of GluN3A (Fig. 1J and *SI Appendix*, Fig. S2A) (39). In addition, iN cells expressed notable levels of kainate receptors (*GRIK1*, *2*, *3*, and *5*) (Fig. 1J). Previous studies have documented developmentally and regionally regulated GluN3A expression in the rodent brain, as well as distinct developmental expression profiles of GluN3A in the human cerebral cortex (40–42), but the high level of GluN3A expression in iN cells was unexpected.

GluN3 isoforms are remarkable in that they form heterotetramers with GluN1 similar to GluN2 isoforms, to which they are evolutionarily related. However, only GluN1 heterotetramers that contain at least one GluN2 subunit are functional glutamate receptors and act as NMDARs, whereas GluN1/GluN3 heterotetramers do not respond to glutamate but behave like excitatory glycine receptors (33, 34, 36, 37). Indeed, GluN3A has been suggested to regulate synaptic GluN2A-containing NMDARs (43). Thus, the abundant expression of GluN3A in iN cells could serve to restrict the recruitment of functional NMDARs to synapses.

### GluN3A deletion selectively uncovers synaptic NMDAR transmission

To test the hypothesis that the rarity of detectable NMDAR EPSCs in iN cells is due to a competitive displacement of GluN2 isoforms from synapses by GluN3A, we deleted GluN3A from H1 human ES cells using lentiviral CRISPR-Cas9 delivery and then derived iN cells from the ES cells lacking GluN3A (Fig. 2A). To delete GluN3A, we transduced the ES cells with a lentiviral vector encoding Cas9 and an efficient single-guide RNA (sgRNA), selected transduced clones, and propagated a pool of more than 50 independent clones as a mixed cell population to avoid clonal CRISPR artifacts. We then confirmed the efficacy of the CRISPR-mediated GluN3A deletion using TIDE analysis (Fig. 2B). Control iN cells (Ctrl) were derived from H1 cells transduced with a vector expressing a non-targeting sgRNA.

**Fig. 2.**
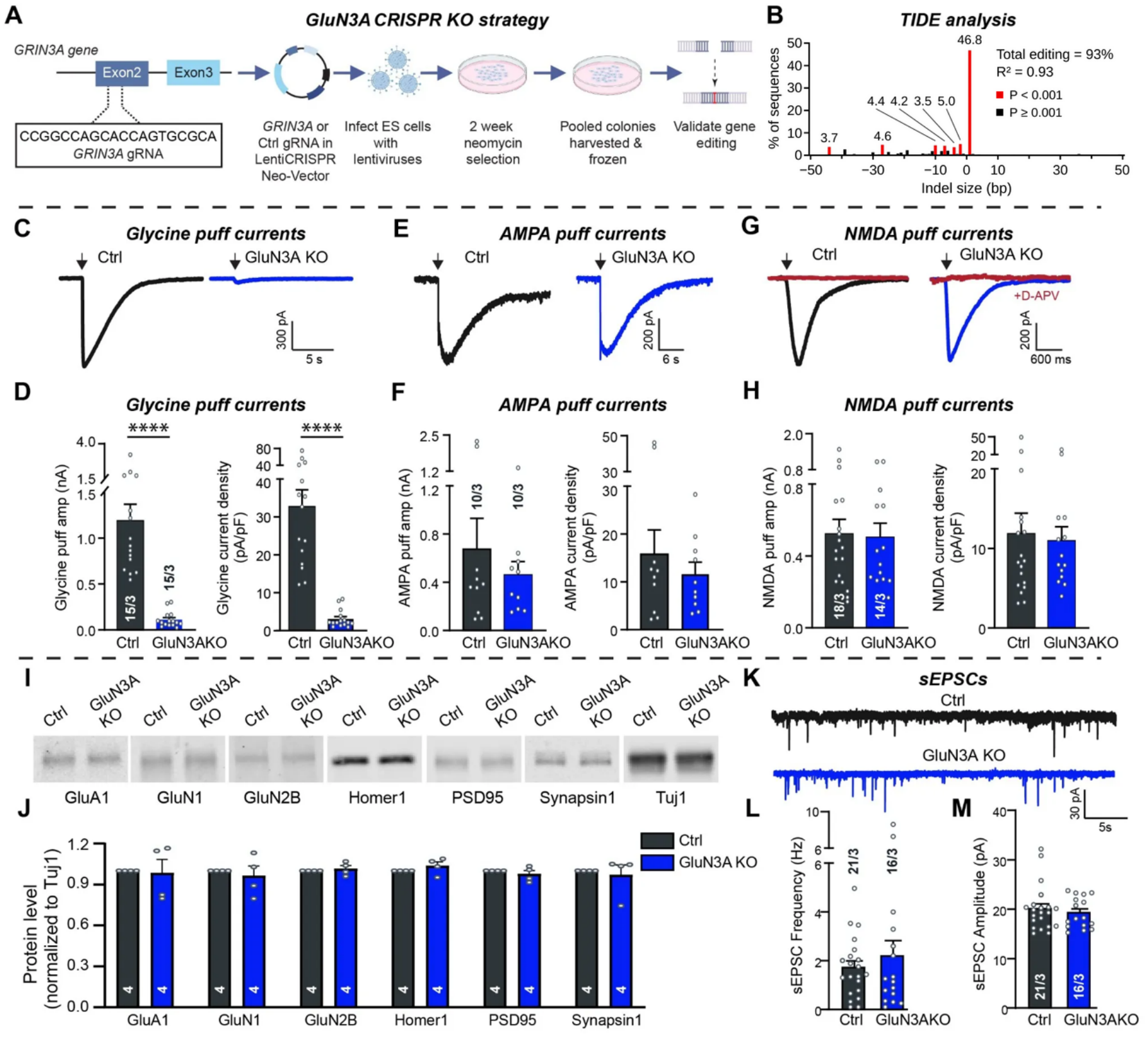
GluN3A deletion selectively suppresses currents induced by glycine puffing without detectably changing currents induced by AMPA or NMDA puffing, synaptic protein levels, or spontaneous EPSCs. **(A)** Strategy for the CRISPR-Cas9-mediated deletion of GluN3A by targeting exon 2. **(B)** Representative TIDE analysis showing the indel distribution in H1 ES cells after CRISPR-Cas9-mediated mutation of GluN3A. TIDE estimated an overall editing efficiency of 93% (R^2^ = 0.93) in the pooled colonies. A 1-bp insertion accounted for 46.8% of sequences. Negative and positive values indicate deletions and insertions, respectively. (**C**–**H**) Systematic analysis of the effect of the GluN3A mutation on currents elicited by externally applied ‘puffed’ glycine (C, D), AMPA (E, F) and NMDA (G, H). Currents were recorded from non-targeting sgRNA control and GluN3A KO iN cells on differentiation days 35–42 before and after a puffing application of glycine (100 µM), AMPA (500 µM), or NMDA (100 µM). Panels C, E, and G display representative traces with G showing that NMDA-induced currents are inhibited by APV, while panels D, F, and H exhibit summary graphs of puffing-induced amplitudes (left) and current densities (right). Note that the GluN3A mutation nearly abolishes glycine puffing-induced currents but has no significant effect on AMPA or NMDA puffing-induced currents. Puffs were applied for 100 ms at 10 psi. **(I and J)** Representative immunoblots (I) and quantifications (J) of GluA1, GluN1, GluN2B, Homer1, PSD95, and Synapsin1 protein levels in control and GluN3A KO iN cells. Tuj1-normalized levels are plotted relative to the corresponding control, set to 1 in each of four independent differentiations. **(K)** Representative spontaneous excitatory postsynaptic current (sEPSC) recordings obtained on differentiation days 35–42 from control and GluN3A KO human iN cells. **(L and M)** sEPSC frequency **(L)** and amplitude **(M)** in control and GluN3A KO iN cells. Bars represent mean ± SEM; individual points represent cells or independent differentiations for immunoblots (numbers indicate cells/independent cultures (D, F, H, L, M) or independent cultures (J) analyzed). In (D), (F), and (H), we compared amplitudes by two-sided unpaired Student’s t tests and current densities by two-sided Welch’s t tests. In (J), we tested log₂(KO/control) ratios against zero using two-sided one-sample t tests with Holm correction across the six proteins. In (L) and (M), two-sided unpaired Welch’s *t* tests gave *P* = 0.5023 for sEPSC frequency and *P* = 0.5169 for amplitude (21 control and 16 GluN3A KO neurons from three differentiations per genotype). ****P < 0.0001.

Since GluN3A-containing receptors are reportedly glycine receptors (33, 34, 36, 37, 44–46), we first assessed the functional consequence of GluN3A deletion on the response of iN cells to a focal application of puffed glycine. Control iN cells exhibited a massive response to puffed glycine (1.19 ± 0.18 nA; current density 32.64 ± 4.50 pA/pF) that was nearly abolished in GluN3A KO iN cells (0.111 ± 0.022 nA; current density 3.09 ± 0.60 pA/pF; Fig. 2 C and D). An AMPA puff also induced a massive response but this response, in contrast to the glycine response, did not differ significantly between control and GluN3A KO iN cells (0.675 ± 0.256 vs. 0.461 ± 0.111 nA, P = 0.4532; 15.79 ± 5.06 vs. 11.60 ± 2.54 pA/pF, P = 0.4715; Fig. 2 E and F). Moreover, the robust NMDA puff-induced responses were also unaltered by the GluN3A deletion (0.522 ± 0.082 vs. 0.503 ± 0.080 nA, P = 0.8703; 11.83 ± 2.59 vs. 10.94 ± 1.77 pA/pF, P = 0.7781; Fig. 2 G and H). Thus, the GluN3A KO nearly abolished glycine-gated currents without significantly altering AMPA- or NMDA-induced currents. The remaining glycine-induced responses observed in GluN3A KO iN cells may be due to canonical glycine receptors that are also expressed in iN cells (Fig. 1J). In all of these experiments, the passive membrane properties of the neurons studied for evoked EPSCs or glycine-, AMPA-, and NMDA-induced currents were not detectably changed by the GluN3A deletion (*SI Appendix*, Fig. S1B–E).

Immunoblotting revealed no significant differences in total levels of GluA1, GluN1, GluN2B, Homer1, PSD95, and Synapsin1 between control and GluN3A KO iN cells across four independent differentiations of iN cells (all Holm-adjusted P values = 1.00, Fig. 2 I and J). Neither spontaneous EPSC frequency (1.72 ± 0.27 vs. 2.19 ± 0.63 Hz, *P* = 0.5023) nor amplitude (20.11 ± 1.00 vs. 19.28 ± 0.78 pA, *P* = 0.5169) differed significantly between control and GluN3A KO iN cells (Fig. 2 K–M). *SI Appendix*, Fig. S2 shows voltage-dependent whole-cell currents (D–F), action-potential firing (G and H), and rheobase (I) in the two groups. For peak Na⁺ and steady-state K⁺ current densities, we detected neither a significant effect of genotype (*P* = 0.5035 and 0.9061, respectively) nor a significant genotype × voltage interaction (*P* = 0.2193 and 0.7392, respectively, *SI Appendix*, Fig. S2E and F). Action potential counts showed no significant effect of genotype (*P* = 0.1602) or genotype × current interaction (*P* = 0.2321). Rheobase did not differ significantly between genotypes (*P* = 0.6531, *SI Appendix*, Fig. S2H and I). The passive membrane properties of neurons analyzed for spontaneous EPSCs are shown in *SI Appendix*, Fig. S2B and C. We next recorded spontaneous excitatory postsynaptic potentials (sEPSPs) and associated action potential firing before and during APV application to examine whether NMDARs contribute to spontaneous network activity (Fig. 3A). Because the CsCl/TEA internal solution can alter firing, we compared each neuron with its own baseline under these recording conditions. APV reduced spontaneous spike frequency in GluN3A KO iN cells (41.2 ± 9.9% of baseline, P = 0.0096), whereas no significant change was detected in control cells (121.4 ± 31.2% of baseline, P = 0.5292, Fig. 3B). Spike amplitudes were not detectably changed by APV in either genotype (control, P = 0.6813, GluN3A KO, P = 0.7886, Fig. 3C). These observations are consistent with a contribution of NMDARs to spontaneous firing in GluN3A KO iN cells.

**Fig. 3.**
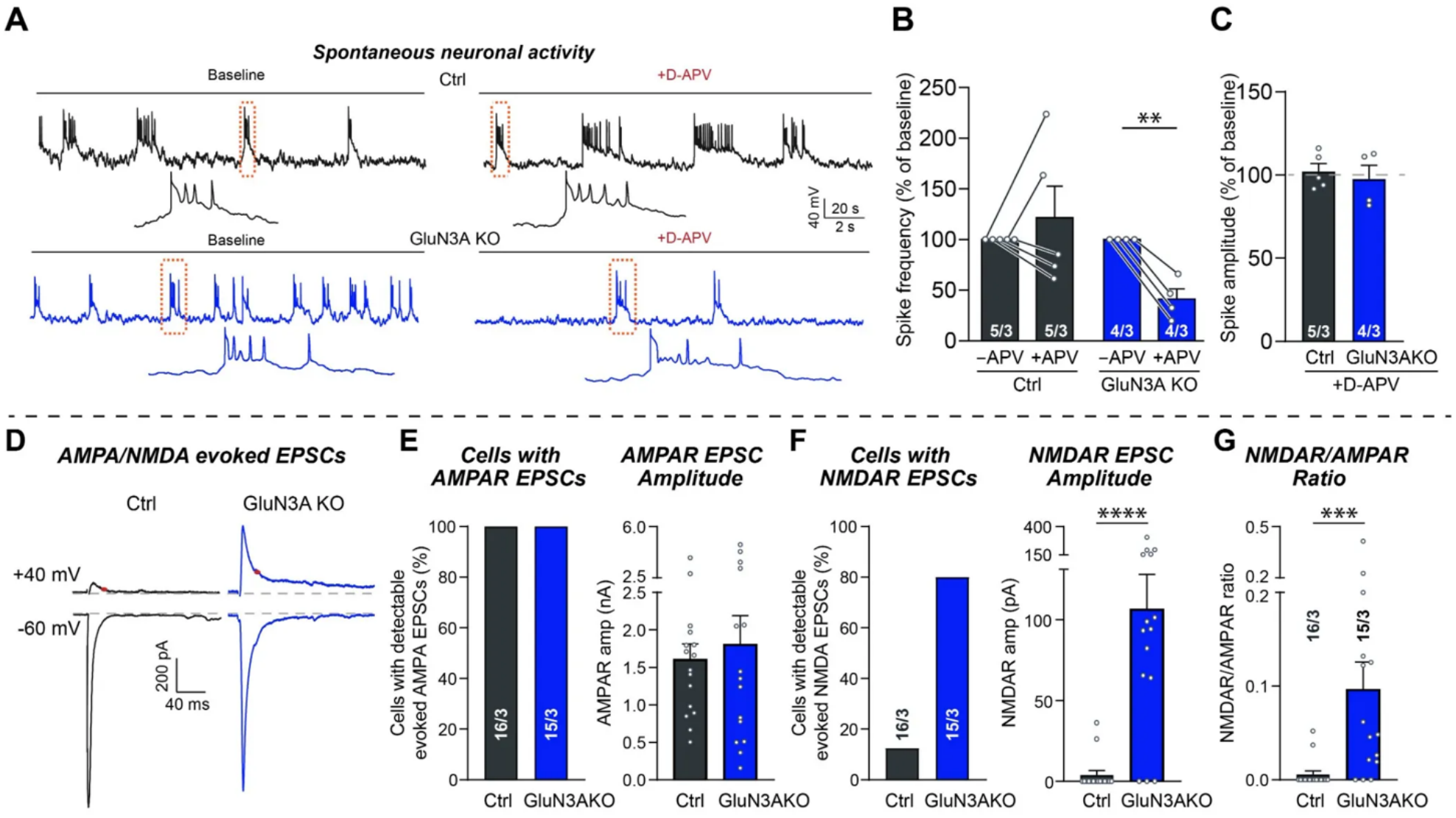
GluN3A deletion renders spontaneous neuronal firing sensitive to the NMDAR-inhibitor APV and enables synaptic NMDAR responses. **(A)** Representative current-clamp recordings of spontaneous excitatory postsynaptic potentials (sEPSPs) and associated action potential firing in control and GluN3A KO iN cells at baseline (Tyrode’s solution supplemented with 10 µM glycine) and during D-APV application. Boxed segments are shown at higher temporal resolution below. All recordings in this figure were obtained on differentiation days 35–42. **(B and C)** Spontaneous action potential frequency (B) and amplitude (C) normalized to each cell’s baseline. Lines in (B) connect the same cell before (−APV, 100%) and during D-APV application (+APV). The dashed line in (C) marks 100%. **(D)** Representative traces of AMPAR EPSCs recorded at −60 mV and NMDAR EPSCs recorded at +40 mV, evoked by extracellular stimulation and recorded in the same cells. Red dots indicate the time of NMDAR EPSC measurement, 20 ms after the AMPAR EPSC peak. The cells and differentiation batches in (D–G) were independent of those used for the shared reference groups in Fig. 4E–J and 6B–G. **(E)** Summary graphs of the success rate of AMPAR EPSC detection (left) and amplitude (right). AMPAR EPSCs were detected in all control and GluN3A KO iN cells. **(F)** Summary graphs of the success rate of NMDAR EPSC detection (left) and amplitude (right). NMDAR EPSCs were detected in 12.5% of control and 80% of GluN3A KO iN cells from 3 independent differentiations. GluN3A disruption increased the fraction of cells with detectable evoked NMDAR EPSCs from 2/16 to 12/15. **(G)** NMDAR/AMPAR ratios calculated from responses recorded in the same cells. Bars represent means ± SEM, except for detection-frequency graphs. Individual points represent cells. Numbers in the graphs indicate the numbers of cells and independent differentiations analyzed. Within each genotype, we used paired t tests for normalized frequencies (B) and one-sample t tests against 100% for amplitudes (C). Other tests were Welch’s t test (E, right), Fisher’s exact test (F, left), and Mann–Whitney tests (F, right, and G). All tests were two-sided. **P < 0.01, ***P < 0.001, ****P < 0.0001.

Next, we measured evoked synaptic responses in an independent cohort of control vs. GluN3A KO iN cells. As before, iN cells exhibited robust AMPAR-EPSCs that were not detectably altered by the GluN3A KO (1.60 ± 0.21 vs. 1.81 ± 0.38 nA; P = 0.6495; Fig. 3 D and E). In contrast, the fraction of iN cells with detectable NMDAR-EPSCs increased from 2/16 control cells to 12/15 GluN3A KO cells (P = 0.0002; Fig. 3F, left). Whereas NMDAR EPSCs were barely detectable in control iN cells, GluN3A KO iN cells exhibited robust NMDAR EPSCs with a mean population amplitude of 106.53 ± 21.54 pA (P < 0.0001; Fig. 3F, right). Similarly, the NMDAR/AMPAR ratio was negligible in control cells but increased to 0.0962 ± 0.0295 in GluN3A KO cells (P = 0.0001; Fig. 3G). Thus, the GluN3A KO unmasks synaptic NMDAR responses without a detectable change in whole-cell NMDA responsiveness or AMPAR-mediated synaptic strength.

### GluN3A deletion increases GluN2B proximity to synapses

Having found that the GluN3A deletion unmasks evoked NMDAR transmission, we asked whether the GluN3A deletion enables non-synaptic GluN2B to move into synapses. GluN2B was analyzed because it was the only GluN2 subunit for which reliable antibodies could be identified for immunocytochemistry in human neurons. Indeed, the GluN3A KO increased the fraction of Homer1 puncta located within 200, 300, or 400 nm of the nearest GluN2B punctum from 28.2% to 60.0%, 39.6% to 69.4%, and 52.1% to 78.0%, respectively (Fig. 4 A and B). The mean density of GluN2B puncta was higher and that of Homer1 puncta lower in GluN3A KO cells, but neither difference reached statistical significance (P = 0.0674 and 0.0668, respectively, Fig. 4C). Puncta volumes were similar between groups (Fig. 4D). This result confirms the proposed mechanism whereby the GluN3A KO enables extrasynaptic NMDARs containing GluN2B to move into synapses.

**Fig. 4.**
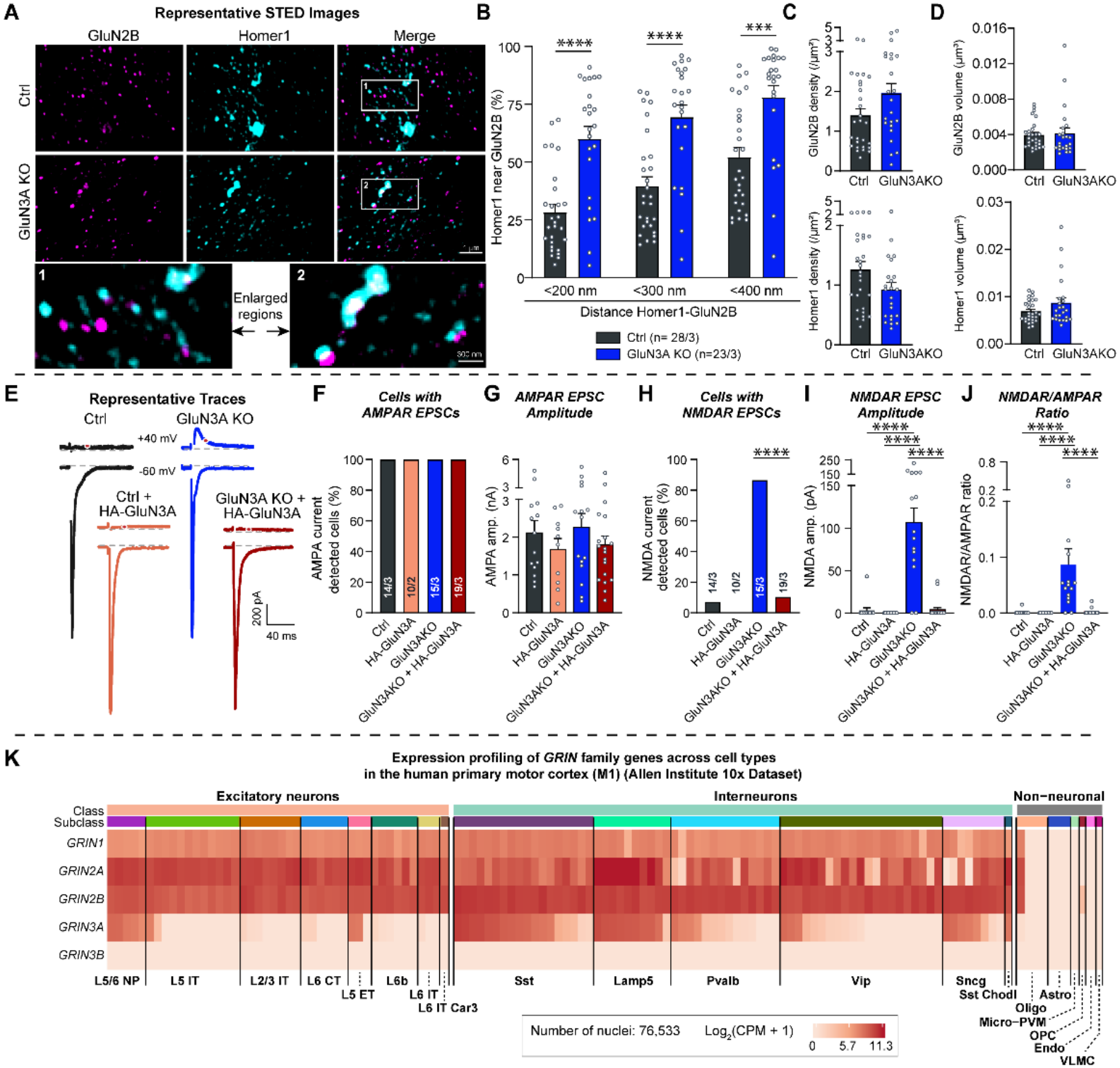
GluN3A deletion increases synaptic GluN2B levels in parallel with enhancing NMDAR EPSCs, while GluN3A re-expression suppresses NMDAR EPSCs. **(A)** Representative STED images of GluN2B (magenta) and the excitatory postsynaptic marker Homer1 (cyan) in control and GluN3A KO iN cells. Boxed regions (1 and 2) are shown at higher magnification below. STED imaging (A–D) and electrophysiological recordings (E–J) were performed on differentiation days 35–42. Scale bars, 1 µm (overviews) and 300 nm (enlarged regions). **(B)** Cumulative percentage of Homer1 puncta located within 200, 300, or 400 nm of the nearest GluN2B punctum. **(C)** Summary graphs of GluN2B puncta density (top) and Homer1 puncta density (bottom). **(D)** Summary graphs of GluN2B puncta volume (top) and Homer1 puncta volume (bottom). For GluN2B and Homer1, respectively, P = 0.7728 and 0.1345. **(E)** Representative electrically evoked AMPAR EPSCs recorded at −60 mV and NMDAR EPSCs recorded at +40 mV in control, control expressing HA-GluN3A, GluN3A KO, and GluN3A KO iN cells expressing HA-GluN3A. Red dots indicate the time of NMDAR EPSC measurement. **(F)** Percentage of cells with detectable evoked AMPAR EPSCs. **(G)** Evoked AMPAR EPSC amplitudes in the four experimental conditions. **(H)** Percentage of cells with detectable NMDAR EPSCs, defined as the EPSC monitored at +40 mV and quantified at 20 ms after the AMPAR EPSC peak. **(I)** Population evoked NMDAR EPSC amplitudes in the four conditions. **(J)** NMDAR/AMPAR amplitude ratios calculated from EPSCs recorded in the same cells. **(K)** Heatmap showing the expression of *GRIN1*, *GRIN2A*, *GRIN2B*, *GRIN3A*, and *GRIN3B* across annotated excitatory neurons, inhibitory neurons, and non-neuronal cell populations in the human primary motor cortex (M1), based on the Allen Institute 10x transcriptomic dataset (51). Each column represents a cluster. Colors indicate the mean log₂(CPM + 1) between the 25th and 75th percentiles within each cluster. The dataset comprises 76,533 nuclei. Bars display means ± SEM, except for detection-frequency graphs (F, H). Points represent individual neurons in electrophysiological and imaging experiments. Statistical analyses were performed using two-way repeated-measures ANOVA followed by Šídák’s multiple-comparisons test (B), two-sided Welch’s t tests for puncta densities (C) and volumes (D), the Kruskal–Wallis test (G), two-sided Fisher’s exact test comparing GluN3A KO cells with and without HA-GluN3A (H), and Kruskal–Wallis tests followed by Dunn’s multiple-comparisons tests (I, J) (***P < 0.001; ****P < 0.0001). In (I) and (J), **** indicates an adjusted P < 0.0001 for GluN3A KO versus each of the other three groups. Control and GluN3A KO recordings in (E–J) are also shown in Fig. 6 B–G as shared reference datasets obtained in the same experiments.

Similarly, the cumulative percentage of Synapsin puncta located within 200, 300, or 400 nm of the nearest GluN2B punctum increased in GluN3A KO iN cells (*SI Appendix*, Fig. S3A and B). After correction for the three comparisons, the increases were significant at 200 and 300 nm but not at 400 nm. As in Fig. 4C, the mean density of GluN2B puncta was higher in GluN3A KO cells, but the difference did not reach significance (control, 1.23 ± 0.15 vs. GluN3A KO, 1.76 ± 0.25 puncta/µm², P = 0.0757, *SI Appendix*, Fig. S3C). GluN2B puncta volume and Synapsin puncta density and volume are shown in *SI Appendix*, Fig. S3D–F. Together, these findings support the conclusion that the GluN3A deletion increases the association of conventional NMDARs with synaptic specializations.

### Re-expression of GluN3A suppresses evoked NMDAR EPSCs

To validate the hypothesis that the CRISPR-mediated GluN3A KO phenotype is indeed due to the GluN3A deletion, we expressed extracellularly HA-tagged GluN3A in control and GluN3A KO iN cells and tested whether HA-GluN3A re-expression suppressed the NMDAR-EPSCs unmasked by GluN3A deletion (Fig. 4 E–J). Evoked AMPAR-EPSCs were detected in every recorded cell across all four conditions: 14/14 control, 10/10 control + HA-GluN3A, 15/15 GluN3A KO, and 19/19 GluN3A KO + HA-GluN3A iN cells (Fig. 4 E and F). Mean AMPAR-EPSC amplitudes were 2.11 ± 0.33 nA, 1.67 ± 0.29 nA, 2.26 ± 0.37 nA, and 1.79 ± 0.24 nA, respectively, and did not differ significantly among the four conditions (P = 0.7140, Kruskal–Wallis test; Fig. 4G). Passive membrane properties of the GluN3A rescue-recording cohort are shown in *SI Appendix*, Fig. S1F.

In contrast to AMPAR-EPSCs, HA-GluN3A re-expression reversed the increase in evoked NMDAR transmission caused by GluN3A deletion but had no effect on control cells that lacked robust NMDAR responses. A detectable NMDAR-EPSC was present in 1/14 control cells, 0/10 control cells expressing HA-GluN3A, 13/15 GluN3A KO cells, and only 2/19 GluN3A KO cells expressing HA-GluN3A (Fig. 4H). Re-expression reduced the NMDAR-EPSC detection frequency in GluN3A KO iN cells from 86.7% to 10.5% (P < 0.0001, two-sided Fisher’s exact test), a level similar to that observed in control cells.

Whereas only one of 14 control neurons exhibited a detectable NMDAR-EPSC (43.2 pA), GluN3A KO neurons exhibited robust NMDAR-EPSCs with a mean amplitude of 106.64 ± 16.78 pA when neurons without detectable responses were included as having zero amplitudes. Expression of HA-GluN3A in GluN3A KO iN cells reduced the mean NMDAR-EPSC amplitude to 3.77 ± 2.60 pA, whereas no NMDAR-EPSCs were detected in any of the control cells expressing HA-GluN3A (P < 0.0001, Kruskal–Wallis test; Fig. 4I). Similarly, the NMDAR/AMPAR ratio was negligible in control neurons but increased to 0.0862 ± 0.0284 in GluN3A KO neurons and was reduced again to 0.0016 ± 0.0012 by HA-GluN3A re-expression in GluN3A KO neurons (P < 0.0001; Fig. 4J). Thus, re-expression of GluN3A reversed the emergence of NMDAR-EPSCs produced by the GluN3A KO, confirming that the GluN3A KO actually caused the recovery of NMDAR responses in iN cells.

The re-expression of HA-tagged GluN3A provided an opportunity to examine its localization. Surface HA-GluN3A puncta were frequently positioned near synapsin-positive presynaptic structures (*SI Appendix*, Fig. S3G). At the 200-nm threshold, 48.33% of HA-GluN3A puncta in control iN cells and 48.46% in GluN3A KO iN cells were located within 200 nm of the nearest synapsin punctum. The cumulative fractions of HA-GluN3A puncta within 200, 300, or 400 nm of synapsin were similar between the two genetic backgrounds (*SI Appendix*, Fig. S3H). Neither puncta density nor median punctum volume differed significantly between the two conditions for surface HA-GluN3A or synapsin (all *P* > 0.25, *SI Appendix*, Fig. S3 I–L). Together, these analyses show that surface-expressed HA-GluN3A is frequently located near the presynaptic marker synapsin and that this distribution is not substantially altered by the GluN3A KO.

### Single-cell RNA-seq data suggest physiological relevance of the GluN3A-mediated regulation of NMDARs

The dramatic effect of GluN3A expression on NMDAR responses in iN cells led us to ask whether a similar expression configuration might exist in the mature brain since GluN3A has been primarily linked to regulating early circuit formation during development, where sustained GluN3A expression can act as a developmental brake on excitatory synapse maturation by restricting dendritic spine stability (47–50). To address this question, we analyzed single-cell RNA-seq databases. We found that in the human primary motor cortex (51) nearly all neuronal clusters expressed *GRIN1* with *GRIN2A* and *GRIN2B* (Fig. 4K). Notably, two clusters of excitatory neurons in layer 5 and 59 of 72 inhibitory neuronal clusters, the latter accounting for 86.9% of the inhibitory nuclei in the dataset, co-expressed genes encoding GluN3A, GluN1, and GluN2 (Fig. 4K), consistent with the observation of glycine-induced excitatory currents in neocortical SST interneurons and basolateral amygdala principal neurons (52). A similar picture emerged from an analysis of SMART-seq3 single-cell RNA-seq data from the mouse basolateral amygdala (53) (*SI Appendix*, Fig. S3M), where functional GluN1/GluN3A excitatory glycine receptors were also previously identified (52). These findings are consistent with the notion that GluN3A co-expression likely regulates canonical NMDARs in selected types of neurons throughout the brain.

### GluN3A deletion enables NMDAR analyses of the autism-associated *NLGN1* mutation

In previous studies, the absence of synaptic NMDAR responses limited the utility of iN cells for translational analyses in neuropsychiatric diseases (3, 6, 11, 14, 15, 54–56). Our finding that simple deletion of GluN3A reveals synaptic NMDARs now provides a potential avenue for studying neuropsychiatric gene mutations that might affect NMDAR responses. As a proof-of-concept, we here examined deletions of *NLGN1*. The protein encoded by *NLGN1*, neuroligin-1, binds neurexins and PSD-95, and loss-of-function mutations in *NLGN1*, like mutations in *NRXN1* and *SHANK3*, have been implicated in autism (57–63).

First, we analyzed the effect of the deletion of *NLGN1* in control human iN cells. We deleted *NLGN1* using the same CRISPR-Cas9 strategy as described above for GluN3A, with the *NLGN1* KO in the resulting mixed H1 ES cell population again confirmed by TIDE analysis (Fig. 5 A and C). We used HA-tagged *NLGN1* as a rescue control to test the specificity of the deletion. Surface expression of the HA-tagged *NLGN1* rescue construct was confirmed by immunocytochemistry (Fig. 5B). We next monitored excitatory synaptic markers in control and *NLGN1* KO iN cells by confocal microscopy (Fig. 5D). Synapsin puncta density, PSD95 puncta density, and the densities of Synapsin puncta associated with PSD95 and PSD95 puncta associated with Synapsin were similar between the two conditions (Fig. 5 E–H). Paired comparisons across the three differentiations yielded a Holm-adjusted P value of 1.00 for each of the four measures. The *NLGN1* KO reduced the amplitude of evoked AMPAR-EPSCs from 1.34 ± 0.26 nA in control iN cells to 0.52 ± 0.08 nA in *NLGN1* KO cells; this phenotype was reversed by re-expression of *NLGN1* which caused an overshoot of the AMPAR-EPSC mean amplitude to 2.39 ± 0.31 nA (Welch’s one-way ANOVA, P < 0.0001, followed by Games–Howell comparisons; control vs. *NLGN1* KO, adjusted P = 0.0195, control vs. rescue, adjusted P = 0.0383, *NLGN1* KO vs. rescue, adjusted P = 0.000101; Fig. 5 I and J). No significant changes in paired-pulse ratios measured at 20- and 50-ms interstimulus intervals (Fig. 5 K and L) or in AMPAR-EPSC decay kinetics were observed (Fig. 5M), consistent with previous studies of the *Nlgn1* KO phenotype in mouse neurons (64–67). Thus, we did not detect a decrease in synapse density that could account for the reduction in AMPAR EPSC amplitude.

**Fig. 5.**
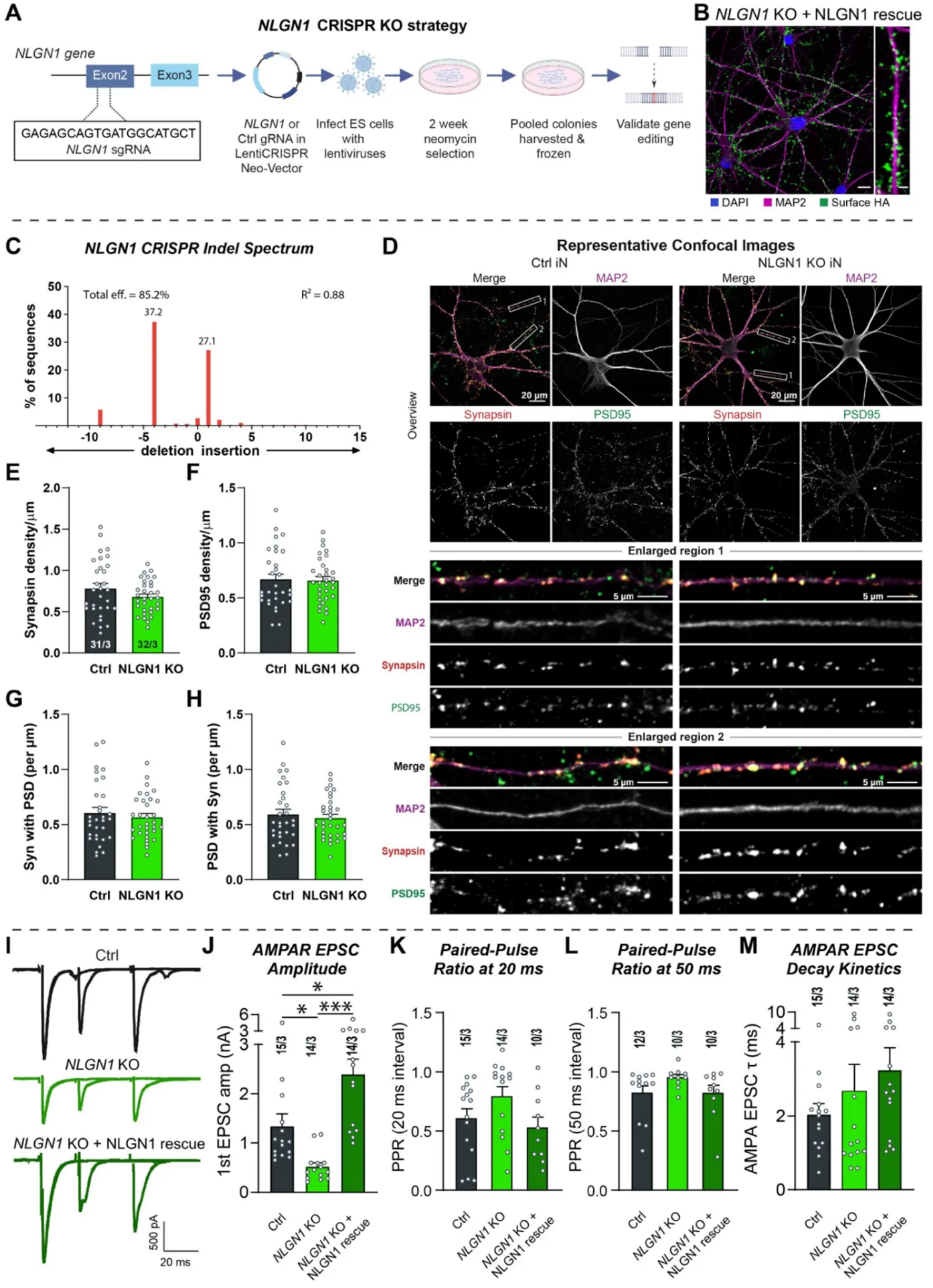
*NLGN1* deletion impairs AMPAR-mediated synaptic transmission in human iN cells without reducing synaptic marker densities. **(A)** Strategy for the CRISPR-Cas9-mediated mutation of *NLGN1* by targeting exon 2, followed by neomycin selection at 300 µg/mL for 14 days. Pooled colonies were analyzed. **(B)** Representative immunofluorescence images of *NLGN1* KO iN cells expressing surface HA-tagged NLGN1. Surface HA is shown in green, MAP2 in magenta, and DAPI in blue. Cultures were imaged on differentiation days 35–42. Scale bars, 10 µm (overview) and 2 µm (enlarged view). **(C)** Tracking of Indels by Decomposition (TIDE) analysis of the *NLGN1*-targeted H1 embryonic stem cell population. The estimated total editing efficiency was 85.2% (R^2^ = 0.88). A 4-bp deletion and a 1-bp insertion accounted for 37.2% and 27.1% of sequences, respectively. Negative and positive values on the x axis indicate deletions and insertions, respectively. **(D)** Representative confocal images of control and *NLGN1* KO iN cells stained for MAP2 (magenta), Synapsin (red), and PSD95 (green). Merged and grayscale single-channel images are shown for each overview and for the two boxed dendritic regions enlarged below. Scale bars, 20 µm (overviews) and 5 µm (enlarged regions). **(E and F)** Densities of Synapsin puncta (E) and PSD95 puncta (F) in control and *NLGN1* KO iN cells. Panels E–H summarize 31 control and 32 KO neurons from three independent differentiations per group. We included puncta whose centers lay within 1.0 µm of the edge of a traced dendrite. **(G and H)** Densities of Synapsin puncta associated with PSD95 puncta (G) and PSD95 puncta associated with Synapsin puncta (H), expressed per µm of dendrite as in (E) and (F). We counted a punctum as associated if its center lay within 1.0 µm of the center of at least one punctum of the other marker in three dimensions. For (E–H), we plotted means ± SEM across neurons and compared genotype means across three paired differentiations using two-sided paired t tests with Holm correction for four comparisons. **(I)** Representative paired-pulse AMPAR EPSCs recorded from control, *NLGN1* KO, and *NLGN1* KO iN cells expressing NLGN1. Traces for the 20- and 50-ms intervals are superimposed. Recordings in (I– M) were obtained on differentiation days 35–42. **(J)** Amplitude of the first evoked AMPAR EPSC in control, *NLGN1* KO, and *NLGN1* KO iN cells expressing NLGN1. **(K)** Paired-pulse ratio measured at a 20-ms interstimulus interval. **(L)** Paired-pulse ratio measured at a 50-ms interstimulus interval. **(M)** AMPAR EPSC decay time constant. Images in (D) and measurements in (E–H) were obtained on differentiation days 35–42. Bars represent means ± SEM. Points represent individual neurons. Numbers in or above bars indicate neurons/independent differentiations. We used Welch’s one-way ANOVA followed by Games–Howell comparisons in (J) and ordinary one-way ANOVA in (K–M). *P < 0.05, ***P < 0.001.

Next, we asked whether *NLGN1* is required for the appearance of evoked NMDAR transmission after the GluN3A deletion. We generated GluN3A/*NLGN1* double KO iN cells and compared them with the shared control and the GluN3A KO reference conditions (Fig. 6A). Evoked AMPAR-EPSCs remained detectable in every recorded cell (14/14 control, 15/15 GluN3A KO, and 20/20 DKO neurons; Fig. 6 B and C). However, the AMPAR-EPSC amplitude decreased from 2.11 ± 0.33 nA in control neurons and 2.26 ± 0.37 nA in GluN3A KO neurons to 1.12 ± 0.19 nA in *NLGN1*/GluN3A double KO neurons (Kruskal–Wallis P = 0.0068, control vs. DKO, adjusted P = 0.0246, GluN3A KO vs. DKO, adjusted P = 0.0101; Fig. 6D). These findings indicate that the *NLGN1* deletion reduces the excitatory synaptic strength in the GluN3A KO neurons similar to control neurons (Fig. 5J). The passive membrane properties of control, GluN3A KO, and *NLGN1*/GluN3A DKO neurons were not significantly different (*SI Appendix*, Fig. S1G).

**Fig. 6.**
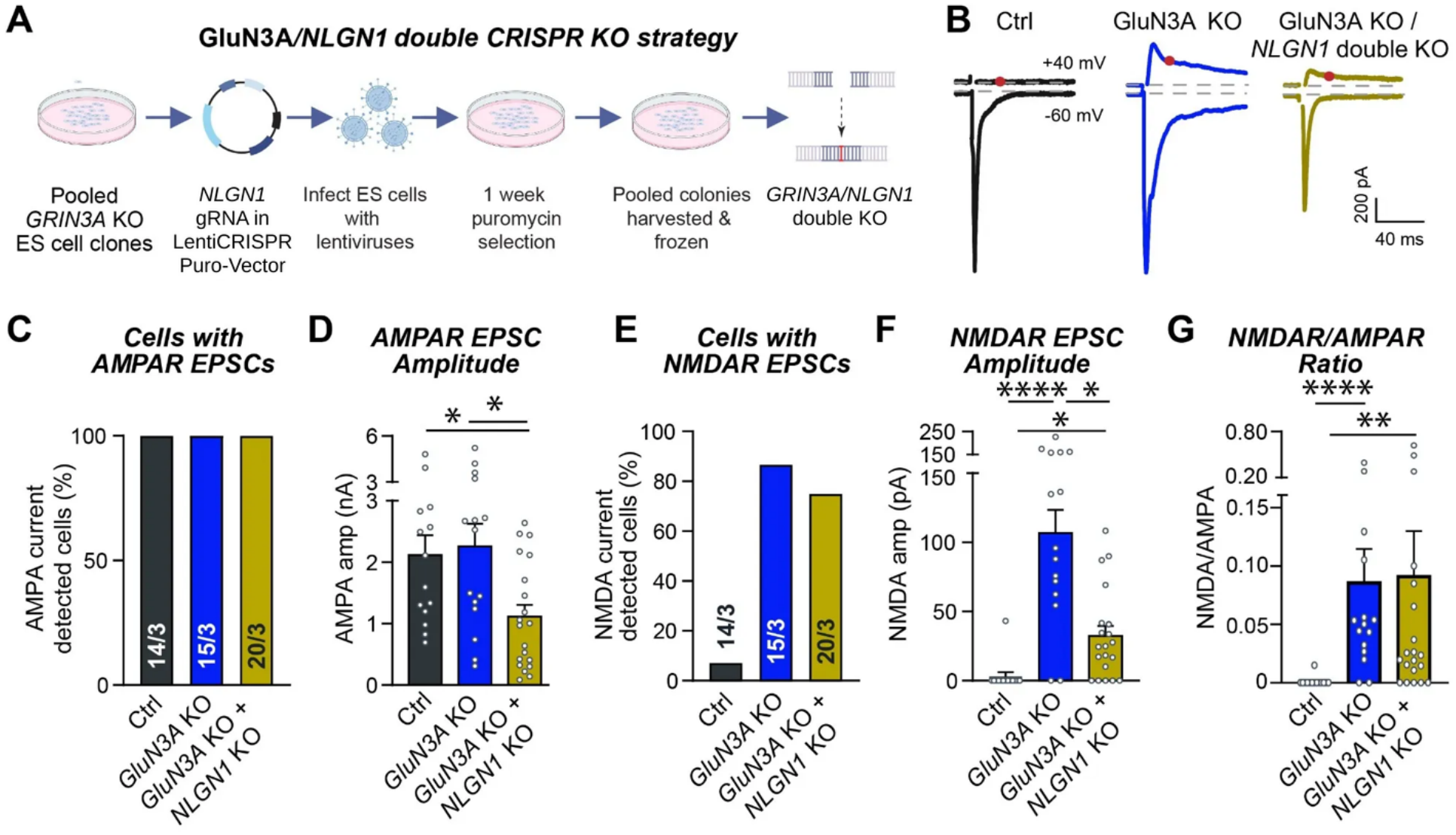
*NLGN1* deletion impairs both AMPAR- and NMDAR-mediated synaptic transmission when analyzed in GluN3A-deficient human iN cells. **(A)** Strategy used to generate GluN3A/*NLGN1* double-knockout (DKO) human iN cells. The DKO population was not analyzed separately by TIDE. **(B)** Representative electrically evoked AMPAR EPSCs and NMDAR EPSCs in control, GluN3A KO, and GluN3A/*NLGN1* DKO iN cells. Recordings in (B–G) were obtained on differentiation days 35–42. Red dots indicate the time point used to measure the delayed NMDAR component. **(C)** Percentage of cells with detectable evoked AMPAR EPSCs: control, 14/14; GluN3A KO, 15/15; and GluN3A/*NLGN1* DKO, 20/20. **(D)** Evoked AMPAR EPSC amplitudes in control, GluN3A KO, and GluN3A/*NLGN1* DKO iN cells. **(E)** Percentage of cells with a detectable delayed NMDAR component: control, 1/14; GluN3A KO, 13/15; and GluN3A/*NLGN1* DKO, 15/20. **(F)** Population evoked NMDAR EPSC amplitudes in the 3 conditions. Cells without a detectable NMDAR component were assigned an amplitude of 0 pA. **(G)** NMDAR/AMPAR amplitude ratios calculated from responses recorded in the same cells. Bars represent means ± SEM, except in (C) and (E), which show detection frequencies. Points represent individual neurons. Numbers in or above bars indicate neurons/independent differentiations. We used Kruskal–Wallis tests followed by Dunn’s tests. In (D), we adjusted for the two comparisons of DKO with the reference groups, and in (F) and (G) for all three pairwise comparisons. Adjusted P values for control versus GluN3A KO, control versus DKO, and GluN3A KO versus DKO were <0.0001, 0.0257, and 0.0191 in (F) and <0.0001, 0.0020, and 0.5594 in (G), respectively. We compared GluN3A KO and DKO detection frequencies by two-sided Fisher’s exact test (E). *P < 0.05, **P < 0.01, ****P < 0.0001. The control and GluN3A KO recordings in (B–G) are the same reference datasets shown in Fig. 4 E–J.

Finally, we analyzed NMDAR-EPSCs in GluN3A/*NLGN1* double KO iN cells. An NMDAR component was observed in 1/14 control cells, 13/15 GluN3A KO cells, and 15/20 double KO cells (Fig. 6E). The NMDAR detection frequency did not differ significantly between GluN3A KO and double KO neurons (86.7% vs. 75.0%; P = 0.6722, two-sided Fisher’s exact test). Thus, *NLGN1* is not required for the emergence of evoked NMDAR transmission induced by the GluN3A deletion. However, the NMDAR EPSC amplitude was greatly reduced by the *NLGN1* deletion on GluN3A KO neurons (GluN3A KO neurons, 106.64 ± 16.78 pA; GluN3A/NLGN1 double KO, 32.23 ± 7.28 pA), with control neurons again exhibiting negligible synaptic NMDAR responses (GluN3A KO vs. double KO, adjusted P = 0.0191, Fig. 6F). The NMDAR/AMPAR ratio was similar between GluN3A KO and GluN3A/*NLGN1* double KO iN cells (0.0862 ± 0.0284 and 0.0916 ± 0.0384, respectively; adjusted P = 0.5594; Fig. 6G). We conclude that the *NLGN1* deletion reduced both AMPAR- and NMDAR-EPSC amplitudes but did not significantly change the NMDAR detection frequency or the NMDAR/AMPAR ratio after deletion of GluN3A, validating the use of the GluN3A KO approach to analyze NMDAR responses in human NGN2-iN cells.

## DISCUSSION

Human stem cell-derived neurons, such as NGN2-iN cells, are widely used to analyze synapses and synaptic impairments in neuropsychiatric and neurodegenerative disease models (1, 3–6, 11, 14, 15, 20, 21, 54–56, 68, 69). However, the lack of robust NMDAR-mediated synaptic responses in these neurons has greatly impeded their use for translational analyses. Here, we show that, although iN cells lack robust evoked NMDAR-EPSCs (1, 17, 24), they exhibit reliable whole-cell currents in response to focal NMDA application (Fig. 1 A–I). Thus, these cells contain extrasynaptic NMDARs that fail to enter synapses. Strikingly, we find that iN cells express high levels of GluN3A (Fig. 1J and *SI Appendix*, Fig. S2A). GluN3 isoforms, similar to GluN2 isoforms, form heterotetramers with GluN1, except that the GluN1-GluN3A heterotetramers are unresponsive to NMDA and glutamate but are instead activated by glycine (33, 34, 36, 70, 71). We demonstrate that iN cells exhibit potent glycine-activated currents that are nearly abolished by the deletion of GluN3A, but that this deletion induces robust synaptic NMDAR-EPSCs in iN cells, whereas re-expression of GluN3A in the GluN3A-deficient iN cells re-suppresses synaptic NMDAR-EPSCs (Fig. 2). Moreover, deletion of GluN3A from iN cells produced a redistribution of GluN2B from extrasynaptic to synaptic localizations. Viewed together, these data suggest that in iN cells, GluN3A-GluN1 complexes displace GluN2-GluN1 complexes from synapses.

Transcriptomics uncovered co-expression of GluN3A with GluN2 subunits in defined subsets of primary human and mouse neurons (51, 53), consistent with a physiological role for the displacement of functional NMDARs from synapses by GluN3A-GluN1 complexes (Fig. 4K and *SI Appendix*, Fig. S3M). Functional GluN3A-GluN1 excitatory glycine receptors have also been implicated in cortical, amygdala, hippocampal and spinal circuits (52, 72, 73).

Moreover, to explore the potential of the recovery of functional synaptic NMDAR EPSCs in iN cells for translational research, we analyzed the effects of deleting *NLGN1* (Fig. 5 and 6), a gene investigated in connection with autism (57, 62, 63, 74–77). The *NLGN1* deletion in iN cells expressing endogenous GluN3A reduced AMPAR-EPSCs (Fig. 5 I and J). We could not reliably assess the effect of this deletion on NMDAR-mediated transmission because detectable NMDAR-EPSCs were rare in control iN cells (Fig. 3F). Deletion of GluN3A, however, exposed NMDAR-EPSCs and enabled us to show that the *NLGN1* deletion produces a robust impairment in NMDAR-EPSC amplitudes, thus documenting the utility of our approach in enabling analyses of NMDARs in iN cells (Fig. 6 A–G).

Several lines of evidence support the conclusion that in iN cells NMDARs are normally displaced from synapses by GluN3A-containing receptors. First, spontaneous EPSCs (Fig. 2 K–M), passive membrane properties (*SI Appendix*, Fig. S1B–E), and whole-cell NMDA responses (Fig. 2 G and H) were unchanged by the GluN3A deletion, suggesting that the overall functional maturation of the neurons was not substantially altered by the GluN3A deletion. The unchanged whole-cell NMDA responses further suggest that the GluN3A deletion does not substantially increase the total functional NMDAR pool. Second, control iN cells exhibited robust glycine-evoked currents that were strongly reduced by the GluN3A deletion, consistent with a contribution from GluN1/GluN3A receptors in control neurons (Fig. 2 C and D) (33, 34, 70). Third, the GluN3A deletion increases the fraction of synaptic marker puncta near GluN2B puncta (Fig. 4 A–D and *SI Appendix*, Fig. S3A–F). Previous studies have demonstrated that GluN3A surface expression and synaptic localization are regulated by endocytosis and phosphorylation dependent trafficking (78, 79). Our imaging approach cannot definitively distinguish whether GluN3A resides within the postsynaptic density itself or in adjacent perisynaptic areas, but the observed proximity is consistent with a local effect on synaptic NMDAR function. Resolving this will require higher-resolution approaches capable of mapping GluN3A relative to conventional NMDARs at the level of individual synapses.

Our findings offer a likely explanation for a long-standing practical limitation of stem cell-derived neurons: the delayed and often sparse appearance of synaptic NMDAR responses, which has complicated disease modeling and NMDAR-directed pharmacology (13, 17). Prior work has shown that resolvable NMDAR responses in *NGN2*-induced neurons emerge only after prolonged culture (DIV58–65) and remain very weak (24). Persistent GluN3A expression could contribute to the delayed appearance of synaptic NMDAR currents in *NGN2*-iN cells. Whether GluN3A levels decline during prolonged culture and account for the later emergence of these currents remains to be tested.

Beyond identifying GluN3A’s role in iN cells, GluN3A-deficient neurons provide an experimental system for dissecting synaptic mechanisms that are otherwise not possible to assess in iN cells. Using this platform, we found that the *NLGN1* deletion reduces both AMPAR- and NMDAR-mediated synaptic strength but does not prevent the appearance of evoked NMDAR currents and does not alter the NMDAR/AMPAR ratio. Prior rodent studies have assigned *NLGN1* a range of context-dependent roles in excitatory and NMDAR-mediated transmission (65, 66, 80–83). Our results indicate that in human neurons, *NLGN1* scales the overall magnitude of excitatory transmission, while GluN3A regulates whether evoked synaptic NMDAR responses are detectable. Thus, *NLGN1* influenced EPSC amplitude, whereas GluN3A primarily determined whether an evoked NMDAR component was detectable. It is interesting that the *NLGN1* deletion had no effect on either synapse density or paired-pulse ratios, but nevertheless suppressed evoked AMPAR- and NMDAR-EPSC amplitudes more than 2-fold. Thus, in iN cells the essential function of *NLGN1* does not consist of a role in synapse formation or maintenance or in regulating the presynaptic release machinery but appears to render synapses otherwise fully functional by mechanisms that are at present unknown.

### Limitations

The focused objective of the current study, namely to develop a reliable approach for analyzing NMDARs in human neurons produced by forced expression of *NGN2* and to test this approach by analyzing the function of *NLGN1*, entails significant limitations since all experiments were performed using *NGN2*-induced neurons derived from H1 ES cells. We have not demonstrated the utility of our method of enhancing synaptic NMDARs in other types of stem cell-derived human neurons and it is unclear if our results are generalizable to such neurons. Thus, analysis of additional embryonic and induced pluripotent stem cell lines will be needed to determine how broadly our method can be applied. Moreover, we used mixed-population CRISPR targeting to minimize clone-specific selection effects. Consequently, the functional measurements represent the combined effects of multiple edited alleles rather than a single defined knockout clone, which avoids artifacts during propagation of clonal lines and thereby is more isogenic than using clonal lines. Furthermore, our imaging analysis -but not the electrophysiology- was limited to GluN2B-containing NMDARs and did not assess other GluN2 isoforms. We also did not analyze tri-heteromeric GluN1/GluN2/GluN3A receptors, which would behave like NMDARs electrophysiologically and thus are largely absent from synapses in the non-GluN3A-deficient naïve iN cells.

### Summary

Here, we find that high expression of GluN3A in stem cell-derived iN cells limits evoked synaptic NMDAR transmission without reducing whole-cell NMDA responsiveness. Removing GluN3A unmasks synaptic NMDAR EPSCs and facilitates studies of postsynaptic mechanisms in human neurons. GluN1/GluN3 and GluN1/GluN2 tetramers compete for recruitment to postsynaptic specializations. GluN2 and GluN3 do not compete for assembly with GluN1 into tetramers as one might have imagined because when GluN3A is expressed at high levels, GluN2/GluN1 complexes are still functionally assembled but rendered extrasynaptic. Our results enable a new approach to analyze NMDARs in stem cell-derived human neurons and support the notion that GluN3A expression is a mechanism of regulating NMDAR responses by titrating the receptor concentrations.

## MATERIALS and METHODS

We induced neuronal differentiation in H1 human embryonic stem cells by expressing *NGN2* and replated the cells on primary mouse glia on day 5. Stanford University’s Administrative Panel on Laboratory Animal Care approved the animal procedures (protocol 18846). We compared control neurons with neurons derived from pooled cells in which we used CRISPR to disrupt *GRIN3A*, *NLGN1*, or both genes. We also examined the effects of re-expressing the corresponding proteins.

On differentiation days 35–42, we measured synaptic and agonist-evoked currents by whole-cell patch clamp and examined synaptic markers by confocal and STED microscopy. We quantified protein abundance by immunoblotting and analyzed gene expression in bulk and single-cell or single-nucleus RNA sequencing datasets. The figure legends specify the statistical tests and sample sizes. The *SI Appendix* provides detailed methods and lists the reagents and software in Table S1.

## Data, Materials, and Software Availability

All raw data for this study will be made publicly available for reanalysis in the Stanford Digital Repository upon acceptance. Public datasets and software are listed in *SI Appendix*, Table S1. Renewable materials are available on request from Thomas C. Südhof.

## AUTHOR CONTRIBUTIONS

J.W. and T.C.S. designed the research; J.W. performed CRISPR-mediated gene editing, electrophysiological recordings, and super-resolution imaging; R.L. performed and analyzed immunoblotting experiments; X.H. performed transcriptomic data analysis; J.R.R. performed electrophysiological recordings of intrinsic membrane properties; J.W. and T.C.S. analyzed and interpreted the data and prepared the figures; M.W. and T.C.S. supervised research; and J.W. and T.C.S. wrote the paper with input from all authors.

## ACKNOWLEDGEMENTS

This study was supported by grants from the NIH (R01MH092931 and R01AG048131).

## References

1. Y. Zhang et al., Rapid single-step induction of functional neurons from human pluripotent stem cells. Neuron 78, 785–798 (2013). 10.1016/j.neuron.2013.05.029.

2. J. E. Kim, et al., Investigating synapse formation and function using human pluripotent stem cell-derived neurons. Proc. Natl. Acad. Sci. U.S.A. 108, 3005–3010 (2011). 10.1073/pnas.1007753108.

3. S. G. Marro et al., Neuroligin-4 Regulates Excitatory Synaptic Transmission in Human Neurons. Neuron 103, 617–626.e6 (2019). 10.1016/j.neuron.2019.05.043.

4. A. Shcheglovitov et al., SHANK3 and IGF1 restore synaptic deficits in neurons from 22q13 deletion syndrome patients. Nature 503, 267–271 (2013). 10.1038/nature12618.

5. S. Chiola et al., Defective AMPA-mediated synaptic transmission and morphology in human neurons with hemizygous SHANK3 deletion engrafted in mouse prefrontal cortex. Mol. Psychiatry 26, 4670–4686 (2021). 10.1038/s41380-021-01023-2.

6. L. Wang et al., Analyses of the autism-associated neuroligin-3 R451C mutation in human neurons reveal a gain-of-function synaptic mechanism. Mol. Psychiatry 29, 1620–1635 (2024). 10.1038/s41380-022-01834-x.

7. F. Rosa et al., In Vitro Differentiated Human Stem Cell-Derived Neurons Reproduce Synaptic Synchronicity Arising during Neurodevelopment. Stem Cell Reports 15, 22–37 (2020). 10.1016/j.stemcr.2020.05.015.

8. X. Shan et al., Fully defined NGN2 neuron protocol reveals diverse signatures of neuronal maturation. *Cell Rep*. Methods 4, 100858 (2024). 10.1016/j.crmeth.2024.100858.

9. P. Fenske et al., Autaptic cultures of human induced neurons as a versatile platform for studying synaptic function and neuronal morphology. Sci. Rep. 9, 4890 (2019). 10.1038/s41598-019-41259-1.

10. T. Bullmann et al., Human iPSC-Derived Neurons with Reliable Synapses and Large Presynaptic Action Potentials. J. Neurosci. 44, e0971232024 (2024). 10.1523/JNEUROSCI.0971-23.2024.

11. S. Chanda et al., Direct Reprogramming of Human Neurons Identifies MARCKSL1 as a Pathogenic Mediator of Valproic Acid-Induced Teratogenicity. Cell Stem Cell 25, 103– 119.e6 (2019). 10.1016/j.stem.2019.04.021.

12. R. S. Lam, F. M. Topfer, P. G. Wood, V. Busskamp, E. Bamberg, Functional Maturation of Human Stem Cell-Derived Neurons in Long-Term Cultures. PLoS One 12, e0169506 (2017). 10.1371/journal.pone.0169506.

13. W. Zhang, P. J. Ross, J. Ellis, M. W. Salter, Targeting NMDA receptors in neuropsychiatric disorders by drug screening on human neurons derived from pluripotent stem cells. Transl. Psychiatry 12, 243 (2022). 10.1038/s41398-022-02010-z.

14. C. Pak et al., Human Neuropsychiatric Disease Modeling using Conditional Deletion Reveals Synaptic Transmission Defects Caused by Heterozygous Mutations in NRXN1. Cell Stem Cell 17, 316–328 (2015). 10.1016/j.stem.2015.07.017.

15. C. Pak, et al., Cross-platform validation of neurotransmitter release impairments in schizophrenia patient-derived NRXN1-mutant neurons. Proc. Natl. Acad. Sci. U.S.A. 118, e2025598118 (2021). 10.1073/pnas.2025598118.

16. M. Meijer et al., A Single-Cell Model for Synaptic Transmission and Plasticity in Human iPSC-Derived Neurons. Cell Rep. 27, 2199–2211.e6 (2019). 10.1016/j.celrep.2019.04.058.

17. R. Nehme et al., Combining NGN2 Programming with Developmental Patterning Generates Human Excitatory Neurons with NMDAR-Mediated Synaptic Transmission. Cell Rep. 23, 2509–2523 (2018). 10.1016/j.celrep.2018.04.066.

18. C. E. Ang, et al., Generation of human excitatory forebrain neurons by cooperative binding of proneural NGN2 and homeobox factor EMX1. Proc. Natl. Acad. Sci. U.S.A. 121, e2308401121 (2024). 10.1073/pnas.2308401121.

19. D. Dimitrov et al., Proteomics-based receptor-ligand matching enhances differentiation maturity of human-stem-cell-derived neurons. Stem Cell Reports 20, 102604 (2025). 10.1016/j.stemcr.2025.102604.

20. C. S. Lim et al., Dysfunction of NMDA receptors in neuronal models of an autism spectrum disorder patient with a DSCAM mutation and in Dscam-knockout mice. Mol. Psychiatry 26, 7538–7549 (2021). 10.1038/s41380-021-01216-9.

21. J. Xu et al., Inhibition of STEP(61) ameliorates deficits in mouse and hiPSC-based schizophrenia models. Mol. Psychiatry 23, 271–281 (2018). 10.1038/mp.2016.163.

22. M. Long et al., Detecting MUNC18-1 related presynaptic dysfunction and rescue in human iPSC-derived neurons. Sci. Rep. 15, 33958 (2025). 10.1038/s41598-025-11059-x.

23. I. Gameiro-Ros et al., Uncovering NMDA receptor-mediated high firing activity in excitatory human neurons. iScience 29, 115061 (2026). 10.1016/j.isci.2026.115061.

24. B. Uzay et al., Neurotransmitter release progressively desynchronizes in induced human neurons during synapse maturation and aging. Cell Rep. 42, 112042 (2023). 10.1016/j.celrep.2023.112042.

25. E. Hergenreder et al., Combined small-molecule treatment accelerates maturation of human pluripotent stem cell-derived neurons. Nat. Biotechnol. 42, 1515–1525 (2024). 10.1038/s41587-023-02031-z.

26. S. Das et al., Increased NMDA current and spine density in mice lacking the NMDA receptor subunit NR3A. Nature 393, 377–381 (1998). 10.1038/30748.

27. M. A. Henson, A. C. Roberts, I. Perez-Otano, B. D. Philpot, Influence of the NR3A subunit on NMDA receptor functions. Prog. Neurobiol. 91, 23–37 (2010). 10.1016/j.pneurobio.2010.01.004.

28. I. Perez-Otano, R. S. Larsen, J. F. Wesseling, Emerging roles of GluN3-containing NMDA receptors in the CNS. Nat. Rev. Neurosci. 17, 623–635 (2016). 10.1038/nrn.2016.92.

29. G. Tong et al., Modulation of NMDA receptor properties and synaptic transmission by the NR3A subunit in mouse hippocampal and cerebrocortical neurons. J. Neurophysiol. 99, 122–132 (2008). 10.1152/jn.01044.2006.

30. I. Perez-Otano et al., Assembly with the NR1 subunit is required for surface expression of NR3A-containing NMDA receptors. J. Neurosci. 21, 1228–1237 (2001). 10.1523/JNEUROSCI.21-04-01228.2001.

31. R. A. Al-Hallaq et al., Association of NR3A with the N-methyl-D-aspartate receptor NR1 and NR2 subunits. Mol. Pharmacol. 62, 1119–1127 (2002). 10.1124/mol.62.5.1119.

32. Y. F. Sasaki et al., Characterization and comparison of the NR3A subunit of the NMDA receptor in recombinant systems and primary cortical neurons. J. Neurophysiol. 87, 2052 –2063 (2002). 10.1152/jn.00531.2001.

33. J. E. Chatterton et al., Excitatory glycine receptors containing the NR3 family of NMDA receptor subunits. Nature 415, 793–798 (2002). 10.1038/nature715.

34. T. Grand, S. Abi Gerges, M. David, M. A. Diana, P. Paoletti, Unmasking GluN1/GluN3A excitatory glycine NMDA receptors. Nat. Commun. 9, 4769 (2018). 10.1038/s41467-018-07236-4.

35. N. Rouzbeh et al., Allosteric modulation of GluN1/GluN3 NMDA receptors by GluN1-selective competitive antagonists. J. Gen. Physiol. 155, e202313340 (2023). 10.1085/jgp.202313340.

36. K. Michalski, H. Furukawa, Structure and function of GluN1-3A NMDA receptor excitatory glycine receptor channel. Sci. Adv. 10, eadl5952 (2024). 10.1126/sciadv.adl5952.

37. J. Kim et al., Structural and mechanistic insights into gating and allosteric modulation of GluN1-GluN3A NMDA receptors. Nat. Struct. Mol. Biol. 33, 1299–1310 (2026). 10.1038/s41594-026-01866-9.

38. K. J. Gan, T. C. Sudhof, Specific factors in blood from young but not old mice directly promote synapse formation and NMDA-receptor recruitment. Proc. Natl. Acad. Sci. U.S.A. 116, 12524–12533 (2019). 10.1073/pnas.1902672116.

39. R. Tian et al., CRISPR Interference-Based Platform for Multimodal Genetic Screens in Human iPSC-Derived Neurons. Neuron 104, 239–255.e12 (2019). 10.1016/j.neuron.2019.07.014.

40. N. J. Sucher et al., Developmental and regional expression pattern of a novel NMDA receptor-like subunit (NMDAR-L) in the rodent brain. J. Neurosci. 15, 6509–6520 (1995). 10.1523/JNEUROSCI.15-10-06509.1995.

41. H. K. Wong et al., Temporal and regional expression of NMDA receptor subunit NR3A in the mammalian brain. J. Comp. Neurol. 450, 303–317 (2002). 10.1002/cne.10314.

42. M. A. Henson et al., Developmental regulation of the NMDA receptor subunits, NR3A and NR1, in human prefrontal cortex. Cereb. Cortex 18, 2560–2573 (2008). 10.1093/cercor/bhn017.

43. I. M. Gonzalez-Gonzalez et al., GluN3A subunit tunes NMDA receptor synaptic trafficking and content during postnatal brain development. Cell Rep. 42, 112477 (2023). 10.1016/j.celrep.2023.112477.

44. E. P. Hurley et al., GluN3A and Excitatory Glycine Receptors in the Adult Hippocampus. J. Neurosci. 44, e0401242024 (2024). 10.1523/JNEUROSCI.0401-24.2024.

45. C. T. Smothers, J. J. Woodward, Pharmacological characterization of glycine-activated currents in HEK 293 cells expressing N-methyl-D-aspartate NR1 and NR3 subunits. J. Pharmacol. Exp. Ther. 322, 739–748 (2007). 10.1124/jpet.107.123836.

46. S. Bossi, L. Pizzamiglio, P. Paoletti, Excitatory GluN1/GluN3A glycine receptors (eGlyRs) in brain signaling. Trends Neurosci. 46, 667–681 (2023). 10.1016/j.tins.2023.05.002.

47. A. Murillo et al., Temporal Dynamics and Neuronal Specificity of Grin3a Expression in the Mouse Forebrain. Cereb. Cortex 31, 1914–1926 (2021). 10.1093/cercor/bhaa330.

48. A. C. Roberts et al., Downregulation of NR3A-containing NMDARs is required for synapse maturation and memory consolidation. Neuron 63, 342–356 (2009). 10.1016/j.neuron.2009.06.016.

49. M. Fiuza, I. Gonzalez-Gonzalez, I. Perez-Otano, GluN3A expression restricts spine maturation via inhibition of GIT1/Rac1 signaling. Proc. Natl. Acad. Sci. U.S.A. 110, 20807–20812 (2013). 10.1073/pnas.1312211110.

50. L. A. Kehoe et al., GluN3A promotes dendritic spine pruning and destabilization during postnatal development. J. Neurosci. 34, 9213–9221 (2014). 10.1523/JNEUROSCI.5183-13.2014.

51. T. E. Bakken et al., Comparative cellular analysis of motor cortex in human, marmoset and mouse. Nature 598, 111–119 (2021). 10.1038/s41586-021-03465-8.

52. S. Bossi et al., GluN3A excitatory glycine receptors control adult cortical and amygdalar circuits. Neuron 110, 2438–2454.e8 (2022). 10.1016/j.neuron.2022.05.016.

53. W. Sun et al., Spatial transcriptomics reveal neuron-astrocyte synergy in long-term memory. Nature 627, 374–381 (2024). 10.1038/s41586-023-07011-6.

54. F. Yi et al., Autism-associated SHANK3 haploinsufficiency causes Ih channelopathy in human neurons. Science 352, aaf2669 (2016). 10.1126/science.aaf2669.

55. Z. Zhang et al., The fragile X mutation impairs homeostatic plasticity in human neurons by blocking synaptic retinoic acid signaling. Sci. Transl. Med. 10, eaar4338 (2018). 10.1126/scitranslmed.aar4338.

56. B. Zhou, J. G. Lu, A. Siddu, M. Wernig, T. C. Sudhof, Synaptogenic effect of APP-Swedish mutation in familial Alzheimer’s disease. Sci. Transl. Med. 14, eabn9380 (2022). 10.1126/scitranslmed.abn9380.

57. M. Nakanishi et al., Functional significance of rare neuroligin 1 variants found in autism. PLoS Genet. 13, e1006940 (2017). 10.1371/journal.pgen.1006940.

58. T. Nguyen, T. C. Sudhof, Binding properties of neuroligin 1 and neurexin 1beta reveal function as heterophilic cell adhesion molecules. J. Biol. Chem. 272, 26032–26039 (1997). 10.1074/jbc.272.41.26032.

59. J. Jeong, et al., PSD-95 binding dynamically regulates NLGN1 trafficking and function. Proc. Natl. Acad. Sci. U.S.A. 116, 12035–12044 (2019). 10.1073/pnas.1821775116.

60. C. M. Durand et al., Mutations in the gene encoding the synaptic scaffolding protein SHANK3 are associated with autism spectrum disorders. Nat. Genet. 39, 25–27 (2007). 10.1038/ng1933.

61. H. G. Kim et al., Disruption of neurexin 1 associated with autism spectrum disorder. Am. J. Hum. Genet. 82, 199–207 (2008). 10.1016/j.ajhg.2007.09.011.

62. M. I. Tejada et al., A novel nonsense homozygous variant in the NLGN1 gene found in a pair of monozygotic twin brothers with intellectual disability and autism. Clin. Genet. 95, 339–340 (2019). 10.1111/cge.13466.

63. B. J. O’Roak et al., Sporadic autism exomes reveal a highly interconnected protein network of de novo mutations. Nature 485, 246–250 (2012). 10.1038/nature10989.

64. S. Chanda, W. D. Hale, B. Zhang, M. Wernig, T. C. Sudhof, Unique versus Redundant Functions of Neuroligin Genes in Shaping Excitatory and Inhibitory Synapse Properties. J. Neurosci. 37, 6816–6836 (2017). 10.1523/JNEUROSCI.0125-17.2017.

65. J. Blundell et al., Neuroligin-1 deletion results in impaired spatial memory and increased repetitive behavior. J. Neurosci. 30, 2115–2129 (2010). 10.1523/JNEUROSCI.4517-09.2010.

66. M. Jiang et al., Conditional ablation of neuroligin-1 in CA1 pyramidal neurons blocks LTP by a cell-autonomous NMDA receptor-independent mechanism. Mol. Psychiatry 22, 375 –383 (2017). 10.1038/mp.2016.80.

67. J. Wang, T. Sudhof, M. Wernig, Distinct mechanisms control the specific synaptic functions of Neuroligin 1 and Neuroligin 2. EMBO Rep. 26, 860–879 (2025). 10.1038/s44319-024-00286-4.

68. S. Essayan-Perez, T. C. Sudhof, Neuronal gamma-secretase regulates lipid metabolism, linking cholesterol to synaptic dysfunction in Alzheimer’s disease. Neuron 111, 3176– 3194.e7 (2023). 10.1016/j.neuron.2023.07.005.

69. A. Siddu, S. Natale, C. H. Wong, H. Shaye, T. C. Sudhof, Aggregation shifts amyloid-beta peptides from synaptogenic to synaptotoxic. J. Clin. Invest. 135, e193407 (2025). 10.1172/JCI193407.

70. Y. Otsu et al., Control of aversion by glycine-gated GluN1/GluN3A NMDA receptors in the adult medial habenula. Science 366, 250–254 (2019). 10.1126/science.aax1522.

71. T. Yuan et al., Expression of cocaine-evoked synaptic plasticity by GluN3A-containing NMDA receptors. Neuron 80, 1025–1038 (2013). 10.1016/j.neuron.2013.07.050.

72. D. Dong et al., A descending glycinergic circuit drives opioid-resistant mechanical pain via spinal GluN3A excitatory glycine receptors in mice. Neuron. Published online September 3, 2026. 10.1016/j.neuron.2026.08.003.

73. L. Pizzamiglio, et al., Excitatory glycine receptors control ventral hippocampus synaptic plasticity and anxiety-related behaviors. Proc. Natl. Acad. Sci. U.S.A. 122, e2501118122 (2025). 10.1073/pnas.2501118122.

74. J. T. Glessner et al., Autism genome-wide copy number variation reveals ubiquitin and neuronal genes. Nature 459, 569–573 (2009). 10.1038/nature07953.

75. C. S. Leblond et al., Genetic and functional analyses of SHANK2 mutations suggest a multiple hit model of autism spectrum disorders. PLoS Genet. 8, e1002521 (2012). 10.1371/journal.pgen.1002521.

76. R. K. Yuen et al., Whole-genome sequencing of quartet families with autism spectrum disorder. Nat. Med. 21, 185–191 (2015). 10.1038/nm.3792.

77. T. Ylisaukko-oja et al., Analysis of four neuroligin genes as candidates for autism. Eur. J. Hum. Genet. 13, 1285–1292 (2005). 10.1038/sj.ejhg.5201474.

78. D. Chowdhury et al., Tyrosine phosphorylation regulates the endocytosis and surface expression of GluN3A-containing NMDA receptors. J. Neurosci. 33, 4151–4164 (2013). 10.1523/JNEUROSCI.2721-12.2013.

79. I. Perez-Otano et al., Endocytosis and synaptic removal of NR3A-containing NMDA receptors by PACSIN1/syndapin1. Nat. Neurosci. 9, 611–621 (2006). 10.1038/nn1680.

80. A. A. Chubykin et al., Activity-dependent validation of excitatory versus inhibitory synapses by neuroligin-1 versus neuroligin-2. Neuron 54, 919–931 (2007). 10.1016/j.neuron.2007.05.029.

81. S. L. Barrow et al., Neuroligin1: a cell adhesion molecule that recruits PSD-95 and NMDA receptors by distinct mechanisms during synaptogenesis. Neural Dev. 4, 17 (2009). 10.1186/1749-8104-4-17.

82. S. Y. Jung, et al., Input-specific synaptic plasticity in the amygdala is regulated by neuroligin-1 via postsynaptic NMDA receptors. Proc. Natl. Acad. Sci. U.S.A. 107, 4710–4715 (2010). 10.1073/pnas.1001084107.

83. X. Wu et al., Neuroligin-1 Signaling Controls LTP and NMDA Receptors by Distinct Molecular Pathways. Neuron 102, 621–635.e3 (2019). 10.1016/j.neuron.2019.02.013.

