## Supporting Information for "GluN3A suppresses synaptic NMDA-receptor responses by displacing synaptic GluN2 in stem cell-derived human neurons"


**This PDF file includes:**

SI Materials and Methods
Figs. S1–S3
Table S1
SI References

### SI Materials and Methods

#### Materials and Data Sources

Renewable materials generated in this study are available on request from Thomas C. Südhof (tcs1@stanford.edu).

The raw data for this study will be made publicly available in the Stanford Digital Repository upon acceptance of the manuscript.

Publicly available transcriptomic datasets analyzed in this study include mouse basolateral amygdala SMART-seq3 data (1) (GEO accession no. GSE246147) and the Allen Institute human primary motor cortex 10x dataset (2).

#### Cell Cultures

##### Human embryonic stem-cell culture

The H1 (WA01) human embryonic stem-cell line carrying a stable doxycycline-inducible *NGN2* cassette was used throughout the study. H1 cells were maintained in StemFlex medium on Matrigel-coated culture ware (1:200 dilution) at 37°C in a humidified incubator containing 5% $CO_2$. For routine passaging, cultures were dissociated with Accutase for approximately 8 min at 37°C.

##### Primary mouse glia cultures

Primary mixed glial cultures were prepared from the cortex of postnatal day 7 CD-1 mice. All procedures were performed under Stanford University APLAC protocol 18846. Cortices were isolated after removal of the meninges; tissue from approximately two pups was used for each 10 cm culture dish. Cortical tissue was digested with papain for 25 min at 37°C, washed three times with DMEM, mechanically triturated, and passed through a 70 µm cell strainer. Cells were plated in DMEM supplemented with 10% fetal bovine serum on Matrigel-coated (1:200) 10 cm dishes.

Glia were passaged with 0.25% trypsin for 10 min on approximate culture day 5 (passage 1) and day 8 (passage 2). Passage-2 cultures were cryopreserved on approximate culture days 10–12 in 90% fetal bovine serum and 10% DMSO. For neuronal feeder layers, passage-2 glia were thawed and replated onto Matrigel-coated 12 mm glass coverslips; this thaw/replating step was designated passage 3. Passage-3 glia typically reached confluence within approximately 3 days and were treated with 4 µM Ara-C for 2–4 days before neuronal co-culture. Feeder layers were typically ready on approximately glial culture day 16. Ara-C was used only during feeder-layer preparation and was not added to induced neuron cultures.

#### Neuronal Induction and Gene Editing

##### Generation of *NGN2*-induced human neurons

On differentiation day −1, H1 cells were dissociated with Accutase for approximately 8 min at 37°C, collected in StemFlex medium containing 2 µM thiazovivin, centrifuged at 300 × g for 3 min, and plated on Matrigel coated 6-well plates. On differentiation day 0, neuronal induction was initiated by complete replacement with DMEM/F12 containing 1× N-2 supplement, doxycycline (6 µg/mL), BDNF (10 ng/mL), laminin (10 ng/mL), and NT-3 (10 ng/mL). The full induction medium was replaced daily through day 4. On differentiation day 5, induced neurons were dissociated with Accutase and replated onto confluent passage-3 mouse glial feeder layers on 12 mm coverslips. Neuron-glia co-cultures were maintained in Neurobasal medium containing 1× B-27 supplement, 1x GlutaMax and 2.5% fetal bovine serum. Half of the culture medium was replaced every 5 days. Unless otherwise stated, electrophysiology, immunostaining, and imaging were performed on differentiation days 35–42.

#### Lentivirus production

Lentiviruses were produced in HEK293T cells grown in 15 cm dishes. For each dish, 9 µg of transfer plasmid, 6 µg of psPAX2, and 3 µg of pMD2.G (18 µg total DNA; 3:2:1 mass ratio) were combined for transfection. PolyJet reagent (54 µL) was diluted in 1 mL serum-free high-glucose DMEM and incubated with the DNA mixture for 10 min before addition to cells maintained in 18 mL complete medium. The medium was replaced approximately 6 h after transfection. Viral supernatant was harvested at 72 h, passed through a 0.45 µm filter, and concentrated by centrifugation at 19,000 × g for 2 h at 4°C. The viral pellet was resuspended in 200 µL DMEM, aliquoted, and stored at −80°C.

#### CRISPR-Cas9-mediated disruption of *GRIN3A* and *NLGN1*

Guide RNAs were designed using the Synthego design platform. Three *GRIN3A* candidate guides were evaluated: CCCGGCCAGCACCAGTGCGC, CCGGCCAGCACCAGTGCGCA, and TTTGTGGTGGCTGCTGAGCA. The selected *GRIN3A* guide, CCGGCCAGCACCAGTGCGCA, targets exon 2. Three *NLGN1* candidate guides were evaluated: TAATTTGGCCACGTGCATCT, TTATGTTTGGAGAGCAGTGA, and GAGAGCAGTGATGGCATGCT. The selected *NLGN1* guide was GAGAGCAGTGATGGCATGCT and targets exon 2. The non-targeting control guide was GCGTGACATATATCGCGGGT.

H1 cells were transduced with lentiviral CRISPR-Cas9 vectors and expanded as mixed edited populations rather than single-cell clones. The *GRIN3A*-edited H1 population comprised more than 50 independent clones. *GRIN3A* single-edited and *NLGN1* single-edited populations were generated with neomycin-selectable vectors and selected with neomycin at 300 µg/mL for 14 days. For generation of the *NLGN1*/*GRIN3A* double-edited population, the neomycin-selected *GRIN3A*-edited H1 population was transduced with a puromycin-selectable *NLGN1* CRISPR vector and selected with puromycin at 4 µg/mL for 7 days. The double-edited population was subsequently maintained under neomycin and puromycin. The original non-targeting sgRNA control and the *GRIN3A* single KO served as the reference groups in both Figs. 4 E–J and 6 B–G. The *GRIN3A* single KO did not undergo additional puromycin selection.

#### Assessment of genome editing by TIDE

Genomic DNA was isolated from control and edited H1 stem-cell populations using the QIAGEN Blood & Cell Culture DNA Mini Kit (Cat# 13323). Target regions were amplified by PCR and subjected to Sanger sequencing by ELIM. Sequencing chromatograms from edited populations were analyzed relative to the corresponding unedited control using TIDE (3). The PCR primer sequences used for *GRIN3A* and *NLGN1* TIDE analysis are listed in Table S1. TIDE was performed on the two single-edited populations. The double-edited population was not analyzed separately by TIDE.

TIDE analysis of the *NLGN1*-edited H1 population yielded an overall editing efficiency of 85.2% (decomposition-model $R^2 = 0.88$). The two dominant modeled alleles were a 4-bp deletion representing 37.2% of the population and a +1-bp insertion representing 27.1%. TIDE analysis of the *GRIN3A*-edited H1 population yielded an overall editing efficiency of 93% (decomposition-model $R^2 = 0.93$). The dominant modeled allele was a +1-bp insertion representing 46.8% of sequences. The six deletions labeled in Fig. 2B each accounted for 3.5%–5.0% of sequences.

#### Expression of HA-GluN3A and HA-NLGN1

Human GluN3A and human *NLGN1* were expressed from lentiviral vectors driven by the human synapsin promoter. In each construct, the HA epitope was positioned in the extracellular N terminus immediately downstream of the endogenous signal peptide, enabling live surface labeling. Concentrated virus (1 µL per 12-mm coverslip) was added when day-5 induced neurons were replated onto passage-3 glia in a final volume of 1 mL per well. The complete medium was replaced 48 h later, and no additional antibiotic selection was applied. HA-GluN3A was expressed in control neurons and *GRIN3A*-edited neurons; HA-NLGN1 rescue was performed in *NLGN1*-edited neurons. Cultures were analyzed at days 35–42.

#### Electrophysiology

#### Whole-cell electrophysiology: general conditions

Whole-cell recordings were performed at room temperature on days 35–42 using an Olympus BX51WI upright microscope, a MultiClamp 700B amplifier, a Digidata 1440A digitizer, and pCLAMP/Clampex 10.2. Signals were low-pass filtered at 2 kHz and digitized at 10 kHz. Patch electrodes had resistances of 3–5 MΩ.

#### Extracellular and intracellular solutions

The standard extracellular solution contained (in mM): 129 NaCl, 5 KCl, 2 $CaCl_2$, 1 $MgCl_2$, 25 HEPES, and 30 D-glucose; pH was adjusted to 7.2–7.4 with NaOH. For evoked synaptic EPSC recordings, 10 µM glycine (0.01 mM) was added to the bath. No supplementary glycine was added to the bath during glycine-puff recordings. For NMDA-puff recordings, $MgCl_2$ was omitted.

The low-chloride $CsMeSO_4$ internal solution, used for glycine-puff recordings, contained (in mM): 135 $CsMeSO_4$, 8 CsCl, 10 HEPES, 0.25 EGTA, 2 Mg-ATP, 0.3 $Na_2$-GTP, 0.1 spermine, and 7 phosphocreatine; pH was adjusted to 7.25–7.30 with CsOH.

The CsCl-based internal solution, used for evoked and spontaneous EPSC recordings and AMPA- and NMDA-puff assays, contained (in mM): 100 CsCl, 10 NaCl, 10 TEA-Cl, 1 $MgCl_2$, 10 EGTA, 40 HEPES, 2 Mg-ATP, 0.3 $Na_2$-GTP, and 4 QX-314. The pH was adjusted with CsOH. For spontaneous current-clamp recordings (Fig. 3 A–C), we omitted QX-314 from this solution while retaining CsCl and TEA-Cl. The potassium-gluconate internal solution, used for recordings of voltage-gated $Na^+$ and $K^+$ currents and intrinsic excitability measurements (Fig. S2 D–I), contained (in mM): 110 potassium gluconate, 10 NaCl, 1 $MgCl_2$, 10 EGTA, 40 HEPES, 2 Mg-ATP, and 0.3 $Na_2$-GTP; pH was adjusted with NaOH.

#### Evoked AMPAR- and NMDAR-mediated EPSCs

Synaptic responses were evoked using an FHC 30204 concentric bipolar stimulating electrode positioned near the recorded neuron. Electrical pulses of 1 ms duration were delivered once every 10 s, and stimulus strength was adjusted to obtain stable responses. AMPAR-mediated EPSCs were recorded at −60 mV. Composite EPSCs were recorded at +40 mV in standard extracellular solution containing 1 mM $MgCl_2$ and 10 µM glycine.

AMPAR EPSC amplitude was measured from the prestimulus baseline to the peak response. AMPAR EPSC decay kinetics were quantified by fitting the decay phase between manually positioned cursors with a single-exponential function in Clampfit. Fits were obtained using the Levenberg-Marquardt algorithm, sum-of-squared-errors minimization, no weighting, and a maximum of 5,000 iterations. The fitted time constant was reported as $\tau$. The delayed NMDAR component was quantified 20 ms after the AMPAR peak, a time point at which the rapidly decaying AMPAR-mediated component is substantially reduced while slower NMDAR-mediated currents persist. A delayed response was classified as detectable when its amplitude exceeded two standard deviations of the prestimulus baseline noise. When an AMPAR EPSC was present but no delayed NMDAR component met this criterion, the NMDAR amplitude was assigned 0 pA for population analyses. The NMDAR/AMPAR ratio was calculated from responses obtained in the same cell.

For paired-pulse measurements, two stimuli were delivered at interstimulus intervals of 20 or 50 ms, and the paired-pulse ratio was calculated as the second EPSC amplitude divided by the first.

#### Puff-evoked receptor currents

Agonists were pressure applied using a Picospritzer III through a glass pipette positioned approximately 50 µm from the soma. Glycine (100 µM), AMPA (500 µM), and NMDA (100 µM) were applied for 100 ms at 10 psi. Cells were held at −60 mV for all three assays. Glycine-puff recordings were performed using the low-chloride CsMeSO4-based internal solution and standard extracellular solution without additional glycine in the bath. NMDA-puff recordings were performed in nominally $Mg^{2+}$-free extracellular solution and were tested for D-APV (100 µM) sensitivity. For the Fig. 1I pharmacological control, three cells were tested before and during D-APV application. Peak current amplitude was measured relative to the prepuff baseline and was normalized to whole-cell capacitance when current density was reported.

#### Spontaneous excitatory postsynaptic currents

Spontaneous excitatory postsynaptic currents (sEPSCs) were recorded at −60 mV in whole-cell voltage clamp and analyzed using Mini Analysis version 6.0.7 (Figs. 2 K–M and S2 B and C). Event frequency was computed from detected events divided by the analyzed recording duration, and event amplitude from the baseline-to-peak current. The sEPSC cohort in Fig. 2 K–M included 21 control and 16 *GRIN3A*-edited neurons from three independent differentiations per genotype. The membrane capacitance and input resistance of these same neurons are shown in Fig. S2 B and C. For sEPSC frequency and amplitude (Fig. 2 L and M), the two-sided Welch’s $t$ tests yielded $P = 0.5023$ (df = 20.50) and $P = 0.5169$ (df = 34.60), respectively.

#### Spontaneous EPSPs and APV-sensitive firing

Spontaneous membrane-potential recordings were obtained in current-clamp mode in control and *GRIN3A*-edited neurons, at baseline in Tyrode’s solution (standard extracellular solution supplemented with 10 µM glycine) and then during D-APV application (Fig. 3 A–C). Because intracellular $Cs^+$ and TEA can suppress $K^+$ currents, we restricted our interpretation to changes within each neuron during D-APV application relative to baseline. We assessed intrinsic excitability separately with a potassium-gluconate internal solution (Fig. S2 G–I). Spontaneous action potential frequency and amplitude during D-APV application were normalized to the respective baseline values measured in the same cells and expressed as percentages of baseline. This analysis included five control and four *GRIN3A*-edited neurons from three independent differentiations per condition. In Fig. 3B, we compared each neuron’s normalized baseline frequency (100%) with its normalized frequency during D-APV application using two-sided paired t tests within each genotype. In Fig. 3C, normalized amplitudes were compared with 100% by two-sided one-sample t tests within each genotype.

#### Voltage-gated $Na^+$ and $K^+$ currents

Voltage-gated membrane currents were recorded in whole-cell voltage clamp using the potassium-gluconate internal and standard extracellular solutions. Cells held at −80 mV were subjected to 100-ms voltage steps spanning −80 to +50 mV. Peak inward $Na^+$ current and steady-state outward $K^+$ current were determined from the step responses and normalized to whole-cell capacitance for the current-density-voltage relationships (Fig. S2 D–F). This analysis included 13 control and eight *GRIN3A*-edited neurons from three independent differentiations.

#### Intrinsic excitability and rheobase

Intrinsic excitability was measured in current clamp using the potassium-gluconate internal solution. Neurons were held near −65 mV and 1-s current steps from −20 to +40 pA in 5-pA increments were delivered to construct firing-frequency–current relationships (Fig. S2 G and H). Rheobase was defined as the smallest injected current evoking at least one action potential (Fig. S2I). The firing/rheobase analysis comprised 17 control neurons from four independent differentiations and 24 *GRIN3A*-edited neurons from five differentiations.

#### Immunolabeling and Microscopy

#### Surface HA immunolabeling

For live surface labeling, human induced neurons were incubated with mouse anti-HA antibody (BioLegend, Cat# 901501; 1:500) diluted in Tyrode’s solution for 10 min at 37°C under non-permeabilizing conditions. Cells were washed three times with DPBS and fixed with 4% paraformaldehyde containing 4% sucrose for 20 min at 4°C. Following fixation, cells were permeabilized with 0.2% Triton X-100 for 5 min and blocked for 1 h at room temperature in PBS containing 4% bovine serum albumin and 3% normal goat serum.

For synaptic-marker staining, neurons were incubated with rabbit anti-Synapsin (Synaptic Systems, Cat# 106 002; 1:1,000) or rabbit anti-Homer1 (Synaptic Systems, Cat# 160 002; 1:1,000) for 1–2 h at room temperature. Where indicated, surface HA-GluN3A was detected using Abberior STAR RED goat anti-mouse IgG (Abberior, Cat# STRED-1001; 1:200), whereas Synapsin or Homer1 was detected using Abberior STAR ORANGE goat anti-rabbit IgG (Abberior, Cat# STORANGE-1002; 1:200). Secondary-antibody incubations were performed for 2 h at room temperature. Coverslips were subsequently washed and mounted using ProLong Gold Antifade Mountant.

#### Immunostaining of GluN2B and synaptic markers

For GluN2B-Homer1 and GluN2B-Synapsin STED analysis, cells were immunostained with mouse monoclonal anti-GluN2B (clone N59/20; NeuroMab/Antibodies Incorporated, Cat# 75-097, 1:500) and rabbit anti-Homer1 (Synaptic Systems, Cat# 160 002, 1:500) or rabbit anti-Synapsin (Synaptic Systems, Cat# 106 002, 1:1000), respectively. For these STED channels, mouse and rabbit primary antibodies were assigned to abberior STAR RED and STAR ORANGE secondaries, respectively.

#### Confocal immunostaining and analysis of synaptic puncta (Fig. 5 B and D–H)

For HA-NLGN1 surface labeling (Fig. 5B) and immunostaining of excitatory synaptic markers for Fig. 5 D–H in human *NGN2*-induced neurons, cultures were examined at DIV35–42. For conventional intracellular immunocytochemistry, neuron-glia cultures on glass coverslips were washed with prewarmed PBS, fixed in 4% paraformaldehyde and 4% sucrose in PBS for 20 min at 4°C, and washed three times in PBS. The cells were permeabilized and blocked in PBS containing 2.5% normal goat serum, 2.5% bovine serum albumin and 0.2% Triton X-100 for 1 h at room temperature. Primary antibodies were diluted in blocking buffer and incubated overnight at 4°C. Antibodies included rabbit anti-Synapsin (Synaptic Systems, Cat# 106 002; 1:1,000), mouse anti-PSD95 (Thermo Fisher Scientific, Cat# MA1-046; 1:500) and chicken anti-MAP2 (EnCor Biotechnology, Cat# CPCA-MAP2; 1:1,000). After three PBS washes, coverslips were incubated for 1 h at room temperature with goat anti-mouse Alexa Fluor 488, goat anti-rabbit Alexa Fluor 546, and goat anti-chicken Alexa Fluor 647 secondary antibodies (Table S1) in blocking buffer, washed three additional times in PBS, and mounted on glass slides.

For live surface labeling of HA-tagged NLGN1, the anti-HA incubation was performed on non-permeabilized neurons before fixation as described under “Surface HA immunolabeling”; synaptic and dendritic markers were labeled after fixation and permeabilization.

Confocal image stacks for Fig. 5 D–H were acquired on a Nikon A1RSi confocal microscope (Nikon, Japan). Synaptic puncta were quantified in Imaris version 10.1.0 (Oxford Instruments/Bitplane). MAP2-positive dendritic regions were used to define the regions of interest (ROIs), and Synapsin-positive and PSD95-positive puncta were quantified separately within these regions.

Synapsin-positive and PSD95-positive puncta were scored as separate populations in Imaris. We retained puncta centered within 1.0 µm of the edge of a traced dendrite. We counted each retained punctum once as associated if at least one retained punctum of the other marker was within 1.0 µm (3D center-to-center distance).

For Fig. 5 E–H, four endpoints were quantified in dendritic ROIs: Synapsin-positive puncta density (5E), PSD95-positive puncta density (5F), the density of Synapsin puncta associated with PSD95 (5G), and the density of PSD95 puncta associated with Synapsin (5H). In each case, density denotes the respective puncta count divided by the analyzed dendritic length and is expressed as puncta/µm. The analysis in Fig. 5 E–H included 31 control and 32 *NLGN1*-edited neurons from three independent differentiations.

#### STED image acquisition and deconvolution

STED images used for Figs. 4 A–D and S3 A–L were acquired using an abberior FACILITY Line STED microscope (abberior instruments GmbH, Göttingen, Germany) equipped with a 60× oil-immersion objective. Surface HA-GluN3A was assigned to the red channel, and Synapsin was assigned to the orange channel. Identical acquisition settings were used for conditions compared within an experiment. Images were deconvolved and processed in the same Huygens session/batch using Huygens Essential 26.04.

#### Object-based STED proximity analysis

Three-dimensional fluorescence image stacks were analyzed using Huygens Object Analyzer. Investigators were blinded to genotype throughout STED image analysis, including threshold selection. For each staining batch, thresholds were set based on background and signal intensity and applied uniformly to both genotypes. Fluorescent puncta were segmented using marker-specific threshold, seed, and minimum object-size settings. Threshold/seed settings were 2.05%/4% for GluN2B and 6.48%/10% for both HA-GluN3A and Synapsin. Minimum object sizes were 24 voxels for GluN2B and HA-GluN3A and 49 voxels for Synapsin and Homer1. Homer1 was segmented using a 5.05% threshold and 10% seed, except for four fields acquired on the third imaging day of biological batch 1, for which a 3.03% threshold was used in both control and GRIN3A-knockout conditions. Distances were expressed in physical units using image-specific spatial calibration.

For GluN2B-Synapsin and GluN2B-Homer1 analyses, three-dimensional Euclidean distances were calculated from the exported object center-of-mass coordinates (C.MassX, C.MassY, and C.MassZ). Each Synapsin or Homer1 punctum served as the starting object, and its distance to the nearest GluN2B punctum was determined. At each distance threshold, the proximity fraction was calculated as the percentage of Synapsin or Homer1 puncta whose nearest GluN2B punctum was located below the specified distance threshold.

For surface HA-GluN3A-Synapsin analysis, Synapsin objects were designated as anchors, and the exported Huygens surface-to-surface distance parameter (a.sSurf) was used. Each HA-GluN3A punctum served as the starting object. The proximity fraction was calculated as the percentage of HA-GluN3A puncta whose minimum surface-to-surface distance to the nearest Synapsin anchor was below the specified threshold. Object surfaces refer to the boundaries of segmented fluorescence objects.

Each field of view corresponded to a distinct neuron. Proximity fractions were quantified for each neuron at distance thresholds of <200, <300, and <400 nm. Each starting object was counted only once at each threshold, irrespective of the number of nearby objects in the other channel. A one-to-one correspondence between puncta was not required. Median nearest-object distances were also calculated for each field of view. Measurements obtained at different distance thresholds from the same neuron were treated as repeated measures.

GluN2B-Homer1 analysis (Fig. 4 A–D) included 28 control and 23 GRIN3A-edited neurons from three independent differentiations. GluN2B-Synapsin analysis (Fig. S3 A–F) included 36 neurons per genotype from four independent differentiations. In both GluN2B analyses, control and KO cultures were paired by differentiation batch. Within each batch, both genotypes were induced on the same day and were fixed and stained on the same day. Surface HA-GluN3A-Synapsin analysis (Fig. S3 G–L) included 33 neurons per condition from four independent differentiations. Puncta densities and volumes were quantified separately for each marker in all three analyses. Densities are expressed as puncta per $µm^2$ of imaged area in the xy plane (Figs. 4C and S3 C, E, I, and L). Volumes are reported in $\mu m^3$. For Fig. S3 J and K, we calculated the median punctum volume for each marker in each neuron.

#### Protein and Gene Expression

##### Immunoblotting and protein quantification

Cultured cells were lysed in RIPA buffer (Thermo Fisher Scientific, Cat# 89901) supplemented with a protease inhibitor cocktail (Roche, Cat# 11873580001). Lysates were clarified by centrifugation at 16,000 × g for 20 min, and the supernatants were mixed with SDS sample buffer. Proteins were separated on Mini-PROTEAN TGX precast gels (Bio-Rad) and transferred to nitrocellulose membranes. Membranes were blocked in 5% (w/v) nonfat dry milk in Tris-buffered saline containing 0.1% Tween-20 (TBST) for 1 h at room temperature, incubated overnight at 4°C with primary antibodies diluted in TBST containing 5% bovine serum albumin, and washed three times for 5 min each in TBST. Membranes were then incubated for 1 h at room temperature with fluorescent secondary antibodies (LI-COR Biosciences; 1:10,000 in TBST containing 5% nonfat milk). After three 10-min washes in TBST, membranes were imaged using an Odyssey CLx Infrared Imaging System (LI-COR Biosciences). Band intensities were quantified in Image Studio Lite version 5.2 (LI-COR Biosciences), with βIII-tubulin (Tuj1) used as a loading control for normalization.

The following primary antibodies were used for immunoblotting: mouse anti-Tuj1 (1:5,000; BioLegend, Cat# 801202), rabbit anti-GluA1 (1:1,000; Millipore, Cat# AB1504), rabbit anti-GluN1 (1:1,000; Millipore, Cat# AB9864), mouse anti-GluN2B (1:1,000; clone N59/20 Cat# 75-097), mouse anti-PSD95 (1:1,000; NeuroMab, clone K28/43), mouse anti-Synapsin1 (1:1,000; Sigma, Cat# MABN894), and rabbit anti-Homer1 (1:1,000; Synaptic Systems, Cat# 160 002). For Fig. 2 I and J, GluA1, GluN1, GluN2B, Homer1, PSD95 and Synapsin immunoblot intensities were normalized to Tuj1 and expressed relative to the corresponding control for each of four independent neuronal differentiations.

#### RNA sequencing and transcriptomic analyses

##### Preprocessing of single-cell and bulk RNA-seq data

Bulk RNA-seq data in Fig. 1J came from three independent differentiations of human iN cells. For Fig. S2A, we analyzed published RNA-seq counts from human iN monocultures (4). For single-cell SMART-seq3 reads from the mouse basolateral amygdala (BLA) and bulk RNA-seq reads from iN cells, we removed adapter sequences with Cutadapt (version 1.18) (5) and trimmed low-quality bases with Trimmomatic (version 0.33) (6). The processed reads with lengths greater than 35 nt were defined as clean reads (parameters: LEADING:20 TRAILING:20 SLIDINGWINDOW: 4:15 MINLEN:35). The filtered reads were aligned to the corresponding reference genomes (mm10 for mouse and hg19 for human) using STAR (version 2.7.10b) (7). The number of reads mapped to each Ensembl gene was counted using HTSeq (version 2.0.1) (8). For the bulk RNA-seq data in Fig. 1J, RPKM was computed as the number of reads which map per kilobase of exon model per million mapped reads for each gene.

##### Clustering and cell type annotation

The gene count matrices of the mouse BLA were processed with Seurat (version 5.2.1) (9) in R (version 4.2.0) software for quality control and downstream analysis. Genes detected in fewer than three cells and cells with fewer than 200 detected genes were excluded. We pooled cells from all four experimental groups in the mouse BLA dataset (1) for Fig. S3M. These groups comprised home cage (HC), no fear (NF), no recall (NR), and fear training and recall (FR). A total of 5,382 cells passed quality control. For clustering, data were normalized using the LogNormalize method with a scale factor of 10,000. Highly variable genes were identified using the variance-stabilizing transformation (vst) method, and the top 2,000 variable features were selected for downstream analysis. Data were scaled, and principal component analysis (PCA) was performed on the highly variable genes, with the top 50 principal components (PCs) computed. Uniform Manifold Approximation and Projection (UMAP) was then applied to the first 30 PCs for dimensionality reduction and visualization. UMAP coordinates, cluster assignments, and cell metadata were extracted and exported for downstream analysis. Clusters were assigned to major cell types using canonical markers: excitatory neurons (Slc17a7), inhibitory interneurons (Gad1), neurons in general (Thy1), oligodendrocytes (Olig1), endothelial/smooth muscle cells (Cldn5), microglia (Cx3cr1), astrocytes (Aldoc), pericytes (Vtn) and macrophages (Mrc1). For the heatmap in Fig. S3M, we converted the expression values obtained with Seurat’s LogNormalize method to z-scores for each gene and grouped cells by cell type.

Cluster-level gene expression for human M1 was obtained from the Allen Brain Map “Human M1 - 10x Genomics (2020)” dataset (trimmed_means.csv and metadata.csv) (2). In this dataset, each value is the 25%–75% trimmed mean of $\log_2(\text{CPM} + 1)$ expression across the nuclei assigned to each cluster. Clusters were mapped to subclasses using the cell metadata and grouped into excitatory, inhibitory, and non-neuronal classes based on subclass labels. To estimate the proportion of inhibitory nuclei in clusters co-expressing *GRIN1*, *GRIN2A/B*, and *GRIN3A*, a cluster was considered positive when the trimmed means of all genes were $> 0$, and positive clusters were weighted by their number of nuclei in the metadata.

#### Statistical Analysis

Electrophysiological recordings were analyzed using Clampfit 10.2 and, for sEPSCs, Mini Analysis 6.0.7. We used GraphPad Prism 10.3.1 for plotting and statistical analysis and SciPy 1.17.0 for the tests specified below. Confocal puncta images for Fig. 5 D–H were acquired using a Nikon A1RSi microscope and quantified using Imaris 10.1.0. STED images for Figs. 4 A–D and S3 A–L were acquired using an abberior FACILITY Line microscope, processed in Huygens Essential 26.04 and quantified with Huygens Object Analyzer.

The presence or absence of a delayed evoked NMDAR component was compared as a binary outcome with two-sided Fisher’s exact tests (Figs. 3F, 4H, and 6E). Fig. 3F compares 2/16 control versus 12/15 GRIN3A-edited neurons. The separate shared-reference cohort in Figs. 4H and 6E comprises 1/14 control and 13/15 GRIN3A-edited cells; Fig. 4H additionally includes 0/10 control plus HA-GluN3A and 2/19 GRIN3A-edited plus HA-GluN3A, while Fig. 6E additionally includes 15/20 GRIN3A/NLGN1 double-edited neurons. Among-group continuous outcomes in Figs. 4 G, I, and J and 6 D, F, and G were analyzed with Kruskal–Wallis tests, with Dunn’s post hoc comparisons as specified in the legends. We used ordinary one-way ANOVA for Fig. 5 K–M. Two-group continuous datasets were analyzed with two-sided Student’s t tests, Welch’s t tests or Mann–Whitney tests as indicated in the figure legends. For the STED proximity analyses, distance threshold was the repeated measure within each neuron. In Fig. S3B, we used two-way repeated-measures ANOVA with the Geisser–Greenhouse correction for effects involving distance. Genotypes were compared separately at each distance by two-sided Welch’s t tests with Šídák correction across the three thresholds. $P < 0.05$ was considered significant. For Fig. S2 E and F, we used separate two-way repeated-measures ANOVAs with genotype as the between-neuron factor and voltage as the within-neuron factor (13 and 14 steps, respectively). For Fig. S2H, 29 of 533 observations were missing. We fitted a linear mixed-effects model by restricted maximum likelihood to the 504 available observations, with genotype, current step (categorical) and their interaction as fixed effects and a random intercept for each neuron. We used the Geisser–Greenhouse correction for effects involving voltage or current ($\varepsilon = 0.2105$, 0.08616 and 0.1819 in Fig. S2 E, F and H, respectively). We compared rheobase (Fig. S2I) using a two-sided unpaired Welch’s *t* test. These analyses did not model differentiation batch. In Fig. 5J, variances differed among the three groups (Brown–Forsythe test, $P = 0.0271$). We analyzed individual neurons without adjustment for differentiation batch using Welch’s one-way ANOVA ($F(2, 20.54) = 19.72$, $P < 0.0001$) followed by Games–Howell comparisons (SciPy 1.17.0). Adjusted P values were 0.0195 for control versus *NLGN1* KO, 0.0383 for control versus rescue and 0.000101 for *NLGN1* KO versus rescue.

For sEPSC frequency and amplitude (Fig. 2 L and M) and the density and median volume of HA-GluN3A and Synapsin puncta (Fig. S3 I–L), we used two-sided unpaired Welch’s *t* tests (SciPy 1.17.0). Each neuron contributed one value per outcome. The tests did not account for clustering by differentiation batch. We report unadjusted *P* values for these comparisons.

Fig. 1 included 18 wild-type (WT) iN cells from six differentiations for evoked AMPAR/NMDAR recording and 10 WT iN cells from three differentiations for NMDA-puff recording (three tested with D-APV). Fig. 2 puff cohorts comprised control/GRIN3A-edited cells of 15/15 for glycine, 10/10 for AMPA and 18/14 for NMDA, respectively; the independent evoked EPSC cohort in Fig. 3 D–G comprised 16 control and 15 *GRIN3A*-edited neurons from three differentiations per genotype. Neither the cells nor the differentiation batches overlapped with the reference groups shared by Figs. 4 E–J and 6 B–G. Fig. 4 rescue recordings comprised 14 control cells (three differentiations), 10 control plus HA-GluN3A (two), 15 GRIN3A-edited (three), and 19 GRIN3A-edited plus HA-GluN3A (three). Fig. 5 NLGN1 single-edit/rescue AMPAR cohort comprised control 15, NLGN1-edited 14 and rescue 14 cells (three differentiations), with partially overlapping subsets for 20-ms and 50-ms paired-pulse analyses as given in Fig. 5 K and L. The Fig. 6 double-edit cohort comprised 14 control, 15 GRIN3A-edited and 20 double-edited cells from three differentiations. Figs. 4 E–J and 6 B–G reuse the same 14-cell control and 15-cell GRIN3A-edited reference datasets.

GluN2B/Homer1 STED proximity (Fig. 4B) included 28/23 control/edited neurons from three differentiations; GluN2B/Synapsin (Fig. S3B) included 36/36 neurons from four differentiations; HA-GluN3A/Synapsin (Fig. S3 H–L) included 33/33 neurons from four differentiations; and confocal Synapsin/PSD95 puncta analysis (Fig. 5 E–H) included 31 control and 32 NLGN1-edited neurons from three differentiations. For Fig. 5 E–H, we averaged puncta densities by genotype within each differentiation. Two-sided paired t tests ($n = 3$ pairs, $df = 2$) yielded unadjusted P values of 0.4426, 0.8943, 0.6977, and 0.7420, respectively. Holm correction across the four tests gave $P = 1.00$ for each. Fig. 2J immunoblot summaries derive from four independent differentiations. For each protein, we calculated the GluN3A KO/control ratio of Tuj1-normalized levels within each differentiation. We tested the four $\log_2$ ratios against zero with a two-sided one-sample t test ($df = 3$) and used Holm’s method to adjust P values across the six proteins.

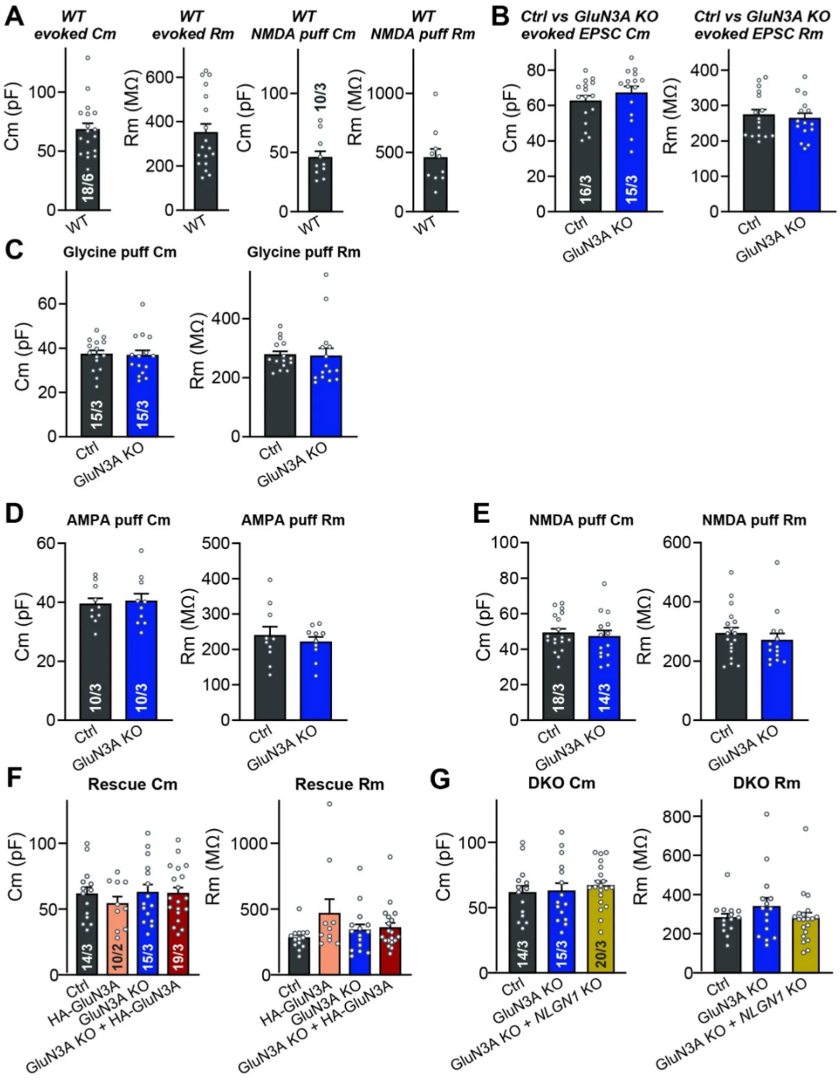


**Fig. S1. Passive membrane properties of iN cells monitored in electrophysiological experiments**

(A) Whole-cell capacitance and input resistance of the wild-type (WT) iN cells used for evoked synaptic recordings and NMDA-puff recordings related to Fig. 1. All recordings (A–G) were made on days 35–42.

(B) Whole-cell capacitance and input resistance of control and GluN3A KO iN cells used for evoked AMPAR and NMDAR EPSC recordings related to Fig. 3.

(C) Whole-cell capacitance and input resistance of control and GluN3A KO iN cells used for glycine-puff recordings.

(D) Whole-cell capacitance and input resistance of control and GluN3A KO iN cells used for AMPA-puff recordings.

(E) Whole-cell capacitance and input resistance of control and GluN3A KO iN cells used for NMDA-puff recordings.

(F) Whole-cell capacitance and input resistance of control, control expressing HA-GluN3A, GluN3A KO, and GluN3A KO iN cells expressing HA-GluN3A used for the rescue experiments related to Fig. 4.

(G) Whole-cell capacitance and input resistance of control, GluN3A KO, and *NLGN1*/GluN3A DKO iN cells used for the experiments related to Fig. 6.

Bars represent mean ± SEM, and individual points represent cells. Panel A is descriptive. Capacitance and input resistance were analyzed separately by two-sided Welch’s t tests in (B–E) and Kruskal–Wallis tests in (F) and (G). No comparison reached significance (all $P > 0.05$).

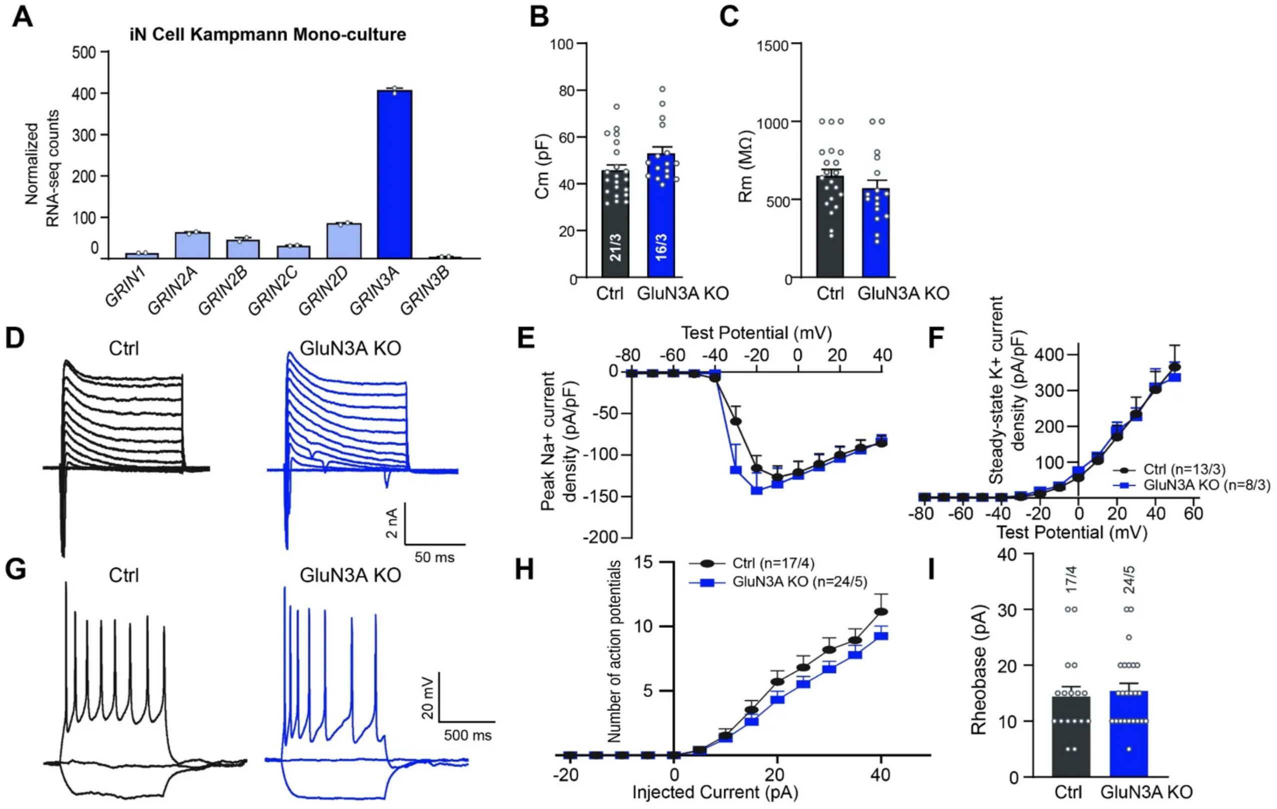



**Fig. S2. NMDAR subunit expression and intrinsic properties of human iN cells**

(A) Relative expression of NMDAR subunit genes in human iN monocultures from the Kampmann dataset (4). Bars show normalized RNA-sequencing counts. GluN3A was the most abundant GluN-family transcript in this dataset.

(B and C) Whole-cell capacitance (B) and input resistance (C) of the cells used for sEPSC recordings related to Fig. 2 K–M.

**(D)** Representative whole-cell currents elicited by voltage steps in control and GluN3A KO iN cells.

**(E and F)** Peak $Na^+$ (E) and steady-state $K^+$ (F) current densities (pA/pF). Plotted test potentials extend from $-80$ to +40 mV in (E) and from $-80$ to +50 mV in (F). Two-way repeated-measures ANOVA showed a voltage effect in both panels ($P < 0.0001$ for each). In (E), neither genotype ($F(1, 19) = 0.4652$, $P = 0.5035$) nor its interaction with voltage ($F(2.526, 47.99) = 1.546$, $P = 0.2193$) was significant. In (F), neither genotype ($F(1, 19) = 0.01428$, $P = 0.9061$) nor its interaction with voltage ($F(1.120, 21.28) = 0.1414$, $P = 0.7392$) was significant.

**(G)** Representative responses to hyperpolarizing and depolarizing current steps.

**(H)** Action potentials per current step. Each step included 14–17 control and 16–24 GluN3A KO neurons. A mixed-effects model showed a significant effect of injected current ($F(2.182, 79.84) = 144.7$, $P < 0.0001$) but no significant effect of genotype ($F(1, 39) = 2.049$, $P = 0.1602$) or genotype × current interaction ($F(2.182, 79.84) = 1.483$, $P = 0.2321$).

**(I)** Rheobase averaged 14.41 ± 1.76 pA in controls and 15.42 ± 1.34 pA in GluN3A KO neurons (two-sided Welch’s $t$ test, $t(32.39) = 0.4536$, $P = 0.6531$).

Electrophysiological recordings in (B–I) were obtained on differentiation days 35–42. Bars show means ± SEM in (B), (C), and (I), with individual points representing cells. Symbols and error bars in (E), (F), and (H) represent means ± SEM. See Fig. 2 for the immunoblot and sEPSC data, and Fig. 3 for APV-sensitive spontaneous firing. The electrophysiological data in (B and C) are shown descriptively.

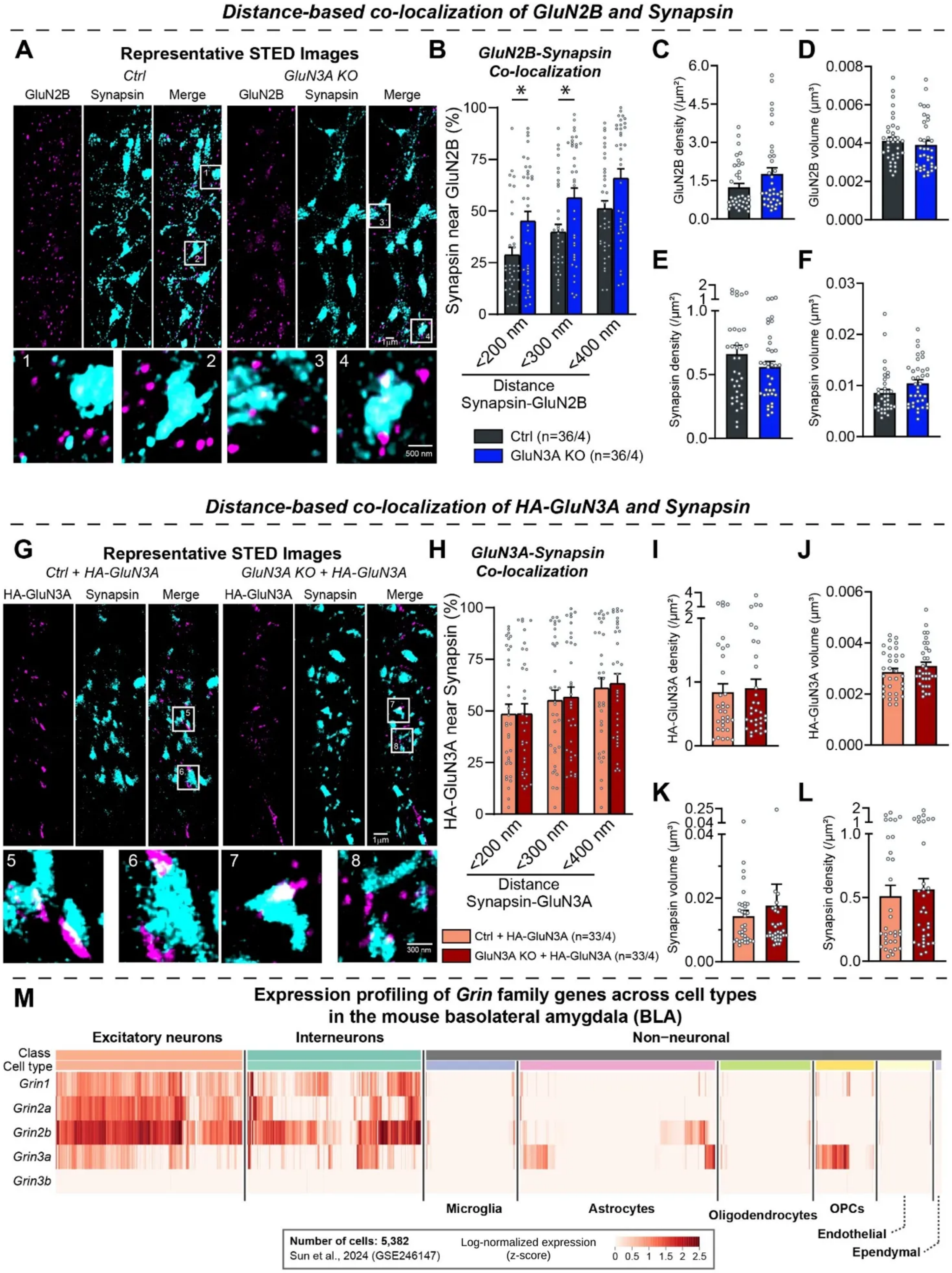


**Fig. S3. STED analysis of the proximity of GluN2B and of HA-GluN3A to Synapsin puncta and expression of *Grin* genes encoding GluN proteins in various cell types of the mouse basolateral amygdala**

(A) Representative STED images of GluN2B (magenta) and the presynaptic marker Synapsin (cyan) in control and GluN3A KO iN cells. Boxed regions 1–4 are shown at higher magnification below. STED imaging for (A–L) was performed on differentiation days 35–42.

(B) Cumulative percentage of Synapsin puncta located within 200, 300, or 400 nm of the nearest GluN2B punctum in control and GluN3A KO iN cells.

**(C** and **D)** Summary graphs of GluN2B puncta density (C) and puncta volume (D). The GluN2B-Synapsin and GluN2B-Homer1 datasets (Fig. 4C) were acquired in separate experiments with different synaptic markers and fields of view. We compared genotypes within each dataset. Absolute densities should not be compared across datasets.

**(E** and **F)** Summary graphs of Synapsin puncta density (E) and puncta volume (F).

**(G)** Representative STED images of surface HA-GluN3A (magenta) and Synapsin (cyan) in control and GluN3A KO iN cells expressing HA-GluN3A. Boxed regions 5–8 are shown at higher magnification below.

**(H)** Cumulative percentage of surface HA-GluN3A puncta located within 200, 300, or 400 nm of the nearest Synapsin punctum.

**(I** and **J)** Summary graphs of surface HA-GluN3A puncta density (I) and median punctum volume per neuron (J).

**(K** and **L)** Summary graphs of median Synapsin punctum volume per neuron (K) and puncta density (L). Data in (H–L) were obtained from control + HA-GluN3A iN cells and GluN3A KO + HA-GluN3A iN cells.

**(M)** Heatmap showing expression patterns of *Grin1*, *Grin2a*, *Grin2b*, *Grin3a*, and *Grin3b* across annotated cell populations in the mouse basolateral amygdala (1). The heatmap shows the 5,382 cells that passed quality control across all four experimental groups (HC, NF, NR, and FR). Colors indicate gene-wise z-scores of expression values normalized with Seurat’s LogNormalize method. The displayed color scale ranges from 0 to 2.5.

Bars represent means ± SEM, and individual points represent neurons. We used two-way repeated-measures ANOVA for (B) and (H). In (B), the main effect of genotype was significant ($P = 0.0095$). Two-sided Welch’s t tests with Šídák correction across the three thresholds gave adjusted P values of 0.0235, 0.0248 and 0.0540 at $<200$, $<300$ and $<400$ nm, respectively ($*P < 0.05$). The main effect of genotype in (H) was not significant ($P = 0.8484$). Two-sided Welch’s t tests gave $P = 0.0757$, 0.4858, 0.2268, and 0.0769 for (C), (D), (E), and (F), respectively. For (I–L), two-sided unpaired Welch’s *t* tests yielded unadjusted *P* values of 0.7517, 0.2588, 0.6421, and 0.6612, respectively (33 neurons per condition from four differentiations). Scale bars, 1 µm in overview images in (A) and (G), 500 nm in magnified regions in (A), and 300 nm in magnified regions in (G). Image acquisition and analysis criteria were applied consistently across experimental conditions.

**Table S1. Reagents, datasets, software, and equipment used in this study**

| Material or resource | Source | Identifier |
| --- | --- | --- |
| **Antibodies** | | |
| Mouse anti-HA | BioLegend | Cat# 901501; RRID: AB_2565006 |
| Rabbit anti-Synapsin | Synaptic Systems | Cat# 106 002; RRID: AB_887804 |
| Rabbit anti-Homer1 (STED and WB) | Synaptic Systems | Cat# 160 002; RRID: AB_2120990 |
| Chicken anti-MAP2 | EnCor Biotechnology | Cat# CPCA-MAP2; RRID: AB_2138173 |
| STAR RED goat anti-mouse IgG (HA-GluN3A and GluN2B STED channels) | abberior | Cat# STRED-1001; RRID: AB_3068620 |
| STAR ORANGE goat anti-rabbit IgG | abberior | Cat# STORANGE-1002; RRID: AB_3068622 |
| Mouse anti-GluN2B/NR2B (clone N59/20; STED and WB) | NeuroMab / Antibodies Incorporated | Cat# 75-097; RRID: AB_10673405 |
| Mouse anti-PSD95 (clone 7E3-1B8) | Thermo Fisher Scientific (Invitrogen) | Cat# MA1-046; RRID: AB_2092361 |
| Mouse anti-βIII-tubulin/Tuj1 (clone TUJ1; WB) | BioLegend | Cat# 801202; RRID: AB_2313773 |
| Rabbit anti-GluA1 (WB) | MilliporeSigma | Cat# AB1504; RRID: AB_2113602 |
| Rabbit anti-GluN1 (WB) | MilliporeSigma | Cat# AB9864; RRID: AB_2112158 |
| Mouse anti-PSD95 (clone K28/43; WB) | NeuroMab / Antibodies Incorporated | Cat# 75-028; RRID: AB_2292909 |
| Mouse anti-Synapsin1 (clone 10.22; WB) | MilliporeSigma | Cat# MABN894 |
| Goat anti-mouse IgG (H+L), Alexa Fluor 488 (Fig. 5 D–H) | Thermo Fisher Scientific (Invitrogen) | Cat# A-11029; RRID: AB_2534088 |
| Goat anti-rabbit IgG (H+L), Alexa Fluor 546 (Fig. 5 D–H) | Thermo Fisher Scientific (Invitrogen) | Cat# A-11010; RRID: AB_2534077 |
| Goat anti-chicken IgY (H+L), Alexa Fluor 647 (Fig. 5 D–H) | Thermo Fisher Scientific (Invitrogen) | Cat# A-21449; RRID: AB_2535866 |
| Fluorescent secondary antibodies (WB) | LI-COR Biosciences | IRDye 680RD; IRDye 800CW |

| Material or resource | Source | Identifier |
| --- | --- | --- |
| **Chemicals, peptides, and recombinant proteins** | | |
| Doxycycline | Sigma-Aldrich | Cat# D9891 |
| StemFlex Medium | Thermo Fisher Scientific | Cat# A3349401 |
| DMEM | Thermo Fisher Scientific | Cat# 11965092 |
| DMEM/F12 | Thermo Fisher Scientific | Cat# 11320082 |
| Neurobasal Medium | Thermo Fisher Scientific | Cat# 21103049 |
| N-2 supplement | Thermo Fisher Scientific | Cat# 17502048 |
| B-27 supplement | Thermo Fisher Scientific | Cat# 17504044 |
| Fetal bovine serum | Sigma-Aldrich | Cat# F2442 |
| BDNF | PeproTech | Cat# 450-02 |
| NT-3 | PeproTech | Cat# 450-03 |
| Laminin | Invitrogen | Cat# 23017-015 |
| Matrigel | Thermo Fisher Scientific | Cat# CB-40234A |
| Neomycin / G418 | Thermo Fisher Scientific | Cat# 11811023 |
| Puromycin | Sigma-Aldrich | Cat# P8833 |
| D-APV | Tocris | Cat# 0106 |
| Glycine | Sigma-Aldrich | Cat# G7126 |
| NMDA | Tocris | Cat# 0114 |
| AMPA | Tocris | Cat# 1074 |
| Accutase | Innovative Cell Technologies | Cat# AT104 |
| Thiazovivin | Axon Medchem | Cat# 1535 |
| Ara-C | Sigma-Aldrich | Cat# C6645 |
| PolyJet | SignaGen Laboratories | Cat# SL100688 |
| Papain | Worthington Biochemical | Cat# LK003150 |
| GlutaMAX supplement | Gibco / Thermo Fisher Scientific | Cat# 35050061 |
| 0.25% trypsin | Gibco / Thermo Fisher Scientific | Cat# 25200056 |

| Material or resource | Source | Identifier |
| --- | --- | --- |
| DAPI Fluoromount-G | SouthernBiotech | Cat# 0100-20 |
| ProLong Gold Antifade Mountant | Thermo Fisher Scientific | Cat# P36930 |
| Bovine serum albumin | Sigma-Aldrich | Cat# A7906 |
| Normal goat serum | Millipore-Sigma | Cat# G9023 |
| RIPA Lysis and Extraction Buffer | Thermo Fisher Scientific | Cat# 89901 |
| Protease inhibitor cocktail | Roche | Cat# 11873580001 |
| Mini-PROTEAN TGX precast protein gels | Bio-Rad | Cat# 4561096 |
| **Critical commercial assays** | | |
| Blood & Cell Culture DNA Mini Kit | QIAGEN | Cat# 13323 |
| PCR master mix for TIDE | Takara | Cat# 639298 |
| **Deposited data and published datasets** | | |
| Study RNA-seq datasets | This paper | See Data and code availability. |
| Published transcriptomic data from NGN2-iN cells | Tian et al. (4) | DOI: 10.1016/j.neuron.2019.07.014 |
| Mouse basolateral amygdala transcriptomics | Sun et al. (1) | DOI: 10.1038/s41586-023-07011-6; GEO: GSE246147 |
| Human primary motor cortex transcriptomics | Bakken et al. (2) | DOI: 10.1038/s41586-021-03465-8; Allen Institute Human M1 10x dataset; https://portal.brain-map.org/ |
| **Experimental models: cell lines and organisms** | | |
| HEK293T/17 | ATCC | Cat# CRL-11268; RRID: CVCL_1926 |
| H1 (WA01) ESCs, doxycycline-inducible NGN2 | Wernig laboratory | Male; parental H1/WA01 RRID: CVCL_9771; passages P40–P50 |
| CD-1 mouse pups (P7) | Südhof laboratory | |
| GRIN3A-edited H1-NGN2 population | This paper | |
| NLGN1-edited H1-NGN2 population | This paper | |
| GRIN3A/NLGN1 double-edited H1-NGN2 population | This paper | |
| **Recombinant DNA** | | |
| psPAX2 packaging plasmid | Südhof laboratory | |
| pMD2.G envelope plasmid | Südhof laboratory | |

| Material or resource | Source | Identifier |
| --- | --- | --- |
| *GRIN3A* LentiCRISPR vector | This paper | Selected sgRNA: CCGGCCAGCACCAGTGCGCA |
| *NLGN1* LentiCRISPR vector | This paper | Selected sgRNA: GAGAGCAGTGATGGCATGCT |
| Non-targeting control sgRNA vector | This paper | sgRNA: GCGTGACATATATCGCGGGT |
| HA-GluN3A expression vector | This paper | Human synapsin promoter; HA tag after signal peptide |
| HA-NLGN1 expression vector | This paper | Human synapsin promoter; HA tag after signal peptide |
| LentiCRISPR backbone, neo/puro derivatives | Wernig laboratory | |
| **Oligonucleotides** | | |
| PCR primers for *GRIN3A* TIDE | This paper | Forward: 5′-GCGGAGGGACCTGGGAGCGG-3′; Reverse: 5′-GCGGCCCGCGTGCGACCAAC-3′ |
| PCR primers for *NLGN1* TIDE | This paper | Forward: 5′-CCACTCTTGCCACACTGCTA-3′; Reverse: 5′-CTGAAAACGACGTTCCCCTG-3′ |
| **Software and algorithms** | | |
| pCLAMP / Clampex / Clampfit | Molecular Devices | Version 10.2 |
| Mini Analysis | Synaptosoft | Version 6.0.7 |
| GraphPad Prism | GraphPad Software | Version 10.3.1 |
| SciPy | SciPy developers | Version 1.17.0 |
| TIDE | Brinkman et al. (3) | https://tide.nki.nl |
| STED image processing and object analysis | Scientific Volume Imaging | Huygens Version 26.04 |
| STED acquisition software | abberior instruments GmbH | Imspector Lightbox |
| Confocal image acquisition software | Nikon | NIS-Elements AR |
| Confocal puncta quantification software | Oxford Instruments / Bitplane | Imaris, version 10.1.0 |
| Cutadapt | Martin (5) | Version 1.18 |
| Trimmomatic | Bolger et al. (6) | Version 0.33 |
| STAR aligner | Dobin et al. (7) | Version 2.7.10b |

| Material or resource | Source | Identifier |
| --- | --- | --- |
| HTSeq | Putri et al. (8) | Version 2.0.1 |
| R | R Core Team | Version 4.2.0 |
| Seurat | Hao et al. (9) | Version 5.2.1 |
| Image Studio Lite | LI-COR Biosciences | Version 5.2 |
| **Other** | | |
| Olympus BX51WI upright microscope | Olympus | Electrophysiology |
| MultiClamp 700B amplifier | Molecular Devices | Whole-cell electrophysiology |
| Digidata 1440A digitizer | Molecular Devices | Electrophysiology |
| FHC 30204 concentric bipolar electrode | FHC | Electrical stimulation |
| Picospritzer III | Parker Hannifin | Pressure application |
| Odyssey CLx Infrared Imaging System | LI-COR Biosciences | Western blot membrane imaging |
| STED microscope | abberior instruments GmbH | FACILITY Line STED |
| Confocal microscope | Nikon | Nikon A1RSi confocal microscope |

#### SI References


1. W. Sun et al., Spatial transcriptomics reveal neuron-astrocyte synergy in long-term memory. *Nature* **627**, 374–381 (2024). 10.1038/s41586-023-07011-6.

2. T. E. Bakken et al., Comparative cellular analysis of motor cortex in human, marmoset and mouse. *Nature* **598**, 111–119 (2021). 10.1038/s41586-021-03465-8.

3. E. K. Brinkman, T. Chen, M. Amendola, B. van Steensel, Easy quantitative assessment of genome editing by sequence trace decomposition. *Nucleic Acids Res.* **42**, e168 (2014). 10.1093/nar/gku936.

4. R. Tian et al., CRISPR Interference-Based Platform for Multimodal Genetic Screens in Human iPSC-Derived Neurons. *Neuron* **104**, 239–255.e12 (2019). 10.1016/j.neuron.2019.07.014.

5. M. Martin, Cutadapt removes adapter sequences from high-throughput sequencing reads. *EMBnet.journal* **17**, 10–12 (2011). 10.14806/ej.17.1.200.

6. A. M. Bolger, M. Lohse, B. Usadel, Trimmomatic: a flexible trimmer for Illumina sequence data. *Bioinformatics* **30**, 2114–2120 (2014). 10.1093/bioinformatics/btu170.

7. A. Dobin et al., STAR: ultrafast universal RNA-seq aligner. *Bioinformatics* **29**, 15–21 (2013). 10.1093/bioinformatics/bts635.

8. G. H. Putri, S. Anders, P. T. Pyl, J. E. Pimanda, F. Zanini, Analysing high-throughput sequencing data in Python with HTSeq 2.0. *Bioinformatics* **38**, 2943–2945 (2022). 10.1093/bioinformatics/btac166.

9. Y. Hao et al., Dictionary learning for integrative, multimodal and scalable single-cell analysis. *Nat. Biotechnol.* **42**, 293–304 (2024). 10.1038/s41587-023-01767-y.
